# An *SPP1*-enriched microglial state and reduced astrocytic synaptic gene expression in schizophrenia

**DOI:** 10.64898/2026.12.07.772110

**Authors:** Yusuke Iino

## Abstract

In schizophrenia, astrocytes show reduced expression of genes involved in synaptic support. Which microglial states accompany this change remains unclear. I developed a hierarchical model to separate donor variation from nuclear sampling error. It achieved the lowest covariance estimation error among six methods in all nine simulation settings. Screening 19 cell classes across 2,008,830 prefrontal nuclei from 335 donors identified *SPP1* as a consistent marker of microglial variation. I then excluded *SPP1* and classified microglial nuclei in each of four brain banks using controls from the other three. A state enriched for *SPP1* and phagocytic markers and depleted of homeostatic markers was more frequent in schizophrenia in every bank. Across 269 donors, adjusted fractions averaged 39.5% in schizophrenia and 25.1% in controls (equal-bank difference 14.4 percentage points, 95% CI 6.4–22.4). Higher state fractions tracked lower astrocytic synaptic program scores in both groups. Spatial transcriptomics showed peak *SPP1* expression in white matter. In PsychAD, *GPNMB*-associated microglia contributed more to the *SPP1*-high fraction in Alzheimer’s disease than in schizophrenia. After downweighting likely members of this subtype, *SPP1*-high nuclei in the state identified without *SPP1* accounted for an estimated 13.6% of all microglial nuclei in schizophrenia versus 6.8% in controls across the four banks. This component tracked lower astrocytic synaptic program scores in schizophrenia across the four banks (partial *r* = −0.68) and in PsychAD (*r* = −0.77). These findings identify a pre-existing microglial state that may signal altered glial support for synaptic plasticity in schizophrenia.

## Introduction

In the prefrontal cortex, schizophrenia is associated with lower dendritic spine density on pyramidal neurons [1] and reduced binding to the synaptic vesicle glycoprotein 2A (SV2A) in vivo [2]. Astrocytes secrete proteins that promote synapse formation [3]. Across individuals, expression of synaptic genes in cortical neurons covaries with expression of genes involved in lipid synthesis and synaptic support in astrocytes. Ling and colleagues termed this coordinated pattern the synaptic neuron and astrocyte program (SNAP) and found lower expression in schizophrenia [4].

Microglia engulf more synaptic material in patient-derived models of schizophrenia [5], yet a study of adult postmortem prefrontal cortex found no clear increase in uptake [6]. Lower expression of mature microglial markers in schizophrenia [7] could reflect altered expression within states, a shift in state frequencies, or both. If a microglial state is more common in schizophrenia, does its frequency also track lower expression of the astrocytic component of SNAP (SNAP-a) within each diagnostic group?

Even large single-nucleus RNA sequencing studies may capture few microglia from a given donor. A group with fewer nuclei per donor can therefore appear more heterogeneous simply because its expression estimates are less precise. Building on multicellular decomposition [8] and methods for estimating sampling variability [9], I developed a hierarchical model that separates donor-specific sampling error from variation in transcriptional programs across individuals.

I screened 19 cell classes across two million prefrontal nuclei from 335 donors in four brain banks [10–13]. Microglia ranked first by the estimated schizophrenia-to-control ratio of between-donor variance. One of three consistent markers of microglial variation was *SPP1*, which encodes osteopontin. This secreted protein promotes synaptic engulfment in mouse models of Alzheimer’s disease [14], and *SPP1* marks a microglial program shared across neurodegenerative disorders [15].

I then defined a microglial state in controls without using *SPP1*. This state was enriched for *SPP1* and more frequent in schizophrenia in every held-out bank. Its contribution to high *SPP1* tracked lower astrocytic synaptic gene expression even after downweighting a *GPNMB*-associated subtype prominent in Alzheimer’s disease.

## Materials and methods

### Study design

I reanalyzed published prefrontal single-nucleus RNA sequencing data from the Human Brain Collection Core (HBCC), McLean, Mount Sinai (MSSM) and New South Wales (NSW, orbitofrontal cortex) [10–13]. The source studies describe consent and ethics oversight. I recruited no participants and collected no tissue. I harmonized cell annotations and analyzed each bank separately. Donors were the units of inference. Coverage determined sample sizes. There was no allocation or blinding.

The original primary analysis estimated the mean *SPP1*-high difference across comparable banks using random effects [16]. Equal weighting estimates the mean difference in these four collections. This contrast and subsequent multigene analyses were exploratory. Training sets overlapped and all banks informed cell-class selection (Supplementary Table 9).

### Donor variation and sampling error

For each donor and class with ≥20 nuclei, I summed unique molecular identifiers (UMIs) by gene and calculated log_2_(1 + counts per million). I learned five factors from controls in three banks at a time. Genes required mean expression ≥10 counts per million and detection in ≥80% of reference controls per class. Within bank and class I adjusted expression for age, sex, postmortem interval, log nuclear yield and log mean depth. Iterative rank-five singular value decomposition of residuals across gene–class pairs filled missing blocks during training. I projected only observed profiles onto the five factors.

After adjustment for diagnosis and these covariates, I modeled score covariance as the sum of between-donor covariance within diagnosis and donor-specific sampling covariance. For screening, I estimated the latter by single-nucleus deletion, corrected leverage-adjusted residual moments and ranked classes by the pooled schizophrenia-to-control ratio of covariance traces.

For microglia, I deleted each of 16 nuclear groups in turn to estimate sampling covariance. Penalized restricted maximum likelihood (REML) shrank diagnostic covariances toward a common target. I compared six estimators by relative squared Frobenius error across nine settings (500 simulations each).

In each training bank, I subtracted the control covariance from the schizophrenia covariance and divided by the sum of their uncorrected traces. The leading eigenvector of the equal-bank mean matrix maximized normalized excess variance. I used its five weights to score donors along the microglial axis. I ranked genes by mean Fisher-transformed partial correlation with the axis, adjusting for diagnosis and covariates. Before testing held-out correlations, I subtracted all three recurrent markers’ contributions from the score.

### Nuclear states and *SPP1* detection

I used the half of a random gene split lacking *SPP1*. In three banks, I sampled 80 nuclei per control donor (with replacement if necessary), selected 700 overdispersed genes and fitted two k-means centroids on 15 principal components of depth-adjusted expression. I labeled the cluster with a positive mean adjusted training-bank difference (schizophrenia minus controls) as A. It had higher *PTPN2* and lower *P2RY12*. I normalized the fourth bank without diagnoses and assigned nuclei to the nearer centroid. I tested marker enrichment [17] using labels learned from the complementary gene set.

Donors required ≥20 microglial nuclei with ≥500 UMIs. I estimated each donor’s cluster A fraction by averaging binary assignments. The *SPP1*-high fraction was the mean hypergeometric probability of detecting ≥2 *SPP1* molecules per nucleus in a draw of 500 UMIs without replacement. I regressed both fractions and their joint fraction on diagnosis, the five covariates, log mean gene detection, log median depth, log depth coefficient of variation, log aggregate gene count and, when complete, pH, RNA integrity and batch.

Standardized group means yielded within-cluster rates. I partitioned the difference into changes in proportions at average rates and changes in rates at average proportions.

### Glial associations and additional cohorts

I projected published SNAP weights [4] onto donor profiles, normalizing by summed absolute matched weights. Within diagnosis, I correlated residuals after adjusting both measures for age, sex, postmortem interval, log nuclear yield and log depth in both populations. I added gene detection and available tissue measures, then an astrocytic Hallmark hypoxia score [18]. Fisher-transformed correlations used equal weights for cluster A and random effects for *SPP1*-high. Paired tests repeated both fits at each donor deletion. I separately projected diagnostic differences onto the leading direction of covariation between cluster A frequency and sign-reversed SNAP-a learned in training controls.

I transferred fixed normalization and centroids trained outside MSSM to PsychAD [19, 20] after screening for possible donor overlap. I calibrated the centroid margin against *SPP1*-high probabilities in 130 controls outside MSSM for prediction in PsychAD. I estimated the PsychAD *SPP1*-high contrast by linear regression with extended covariates. I analyzed the Seattle Alzheimer’s Disease Brain Cell Atlas (SEA-AD) [21, 22], GSE174367 [23] and lifespan controls [24] separately.

In Visium sections [25], I adjusted for depth, staining and estimated cellular RNA composition. Within domains, I multiplied standardized *SPP1* residuals by the difference in mean *CD44* residuals [26] at approximately 100 versus 300–500 µm and averaged products per donor. I repeated nuclear analyses after excluding nuclei expressing perivascular macrophage markers.

I compared atlas-defined subtype contributions and microglial programs [27] in a broader PsychAD sample, examining age and sex matching and adjustment for neuropathology. A 150-gene ridge logistic model excluding *SPP1* estimated *GPNMB*-associated subtype probability *p* by fivefold cross-validation across PsychAD donors. I transferred the full model to the original banks and SEA-AD. I multiplied each *SPP1*-high probability by *p* or 1 − *p* and summed within A and B, dividing each contribution by all eligible microglial nuclei per donor.

### Statistical inference

For principal equal-bank contrasts I used a studentized wild bootstrap with 19 999 donor-level draws and heteroscedasticity-consistent (HC3) leverage adjustment. Random-effects weights were inversely proportional to the sum of donor jackknife variance and Paule–Mandel between-bank variance. Modified Hartung–Knapp intervals used three degrees of freedom for four banks. Pointwise 95% intervals condition on fitted classifiers. Tests were two-sided unless specified. Supplementary Methods detail Holm and Benjamini–Hochberg adjustments [28], the pathway screen [29] and sensitivity analyses. No correction covered all exploratory decisions.

## Results

### *SPP1* tracks microglial variation across four brain banks

I analyzed 2 008 830 prefrontal nuclei from 335 donors in four brain banks (Fig. 1a,b). For each of 19 cell classes, the hierarchical model partitioned the covariance of five transcriptional scores into between-donor variation and within-donor sampling error (Fig. 1c).

**Figure 1.**
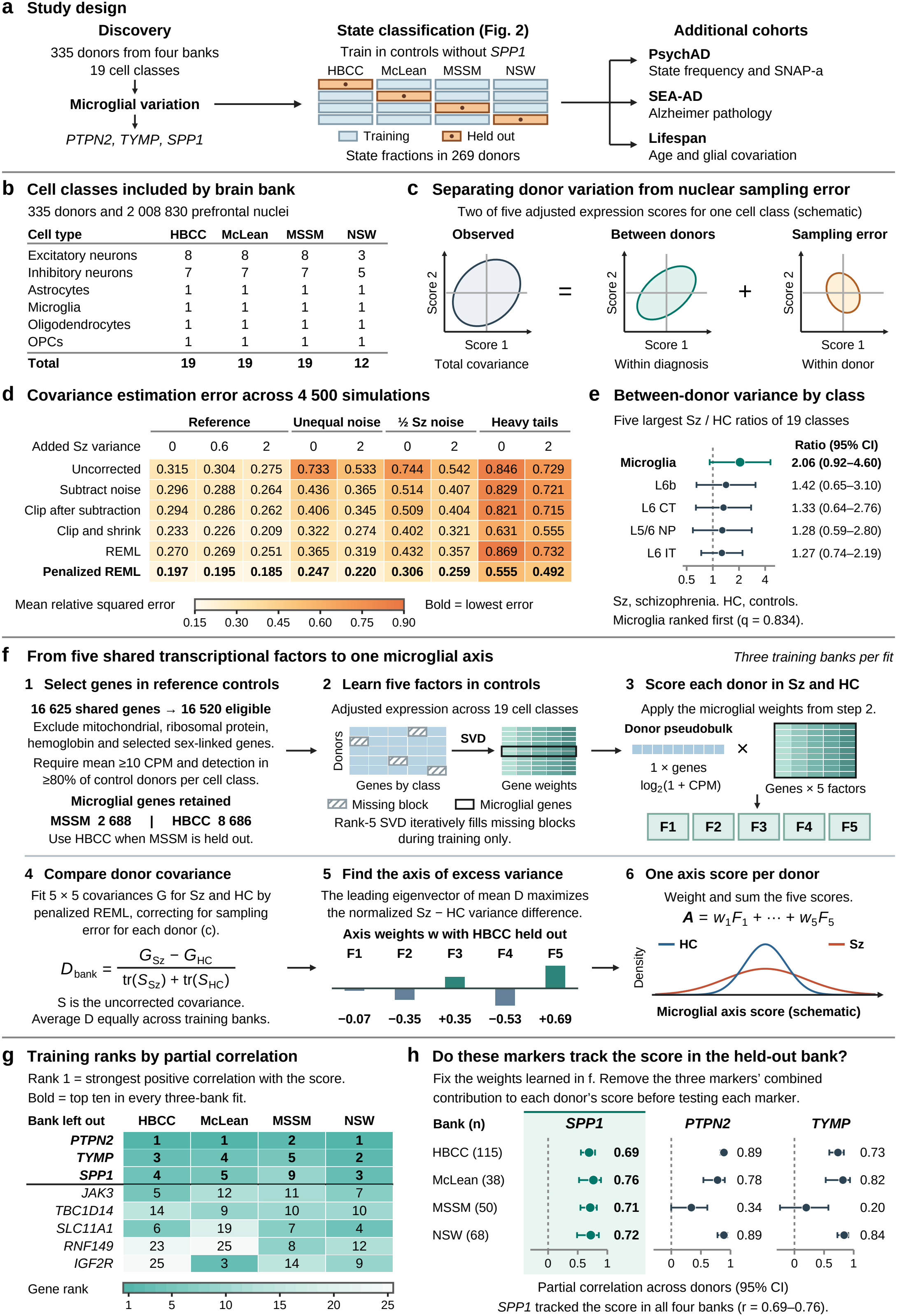
From a screen of donor variation to three microglial markers. **a**, Training and held-out banks. Sz, schizophrenia. HC, controls. **b**, Cell-class coverage. OPCs, oligodendrocyte precursor cells. **c**, Two of five scores illustrate covariance decomposition. **d**, Mean relative squared estimation error. Bold indicates minima. **e**, Five highest variance ratios with random-effects 95% confidence intervals (CIs). **f**, Axis estimation by singular value decomposition (SVD) and REML. CPM, counts per million. Densities are schematic. **g**, Training ranks by partial correlation. **h**, Held-out correlations with jackknife 95% CIs after removing all three markers from the score.

Penalized restricted maximum likelihood (REML) gave the lowest mean covariance estimation error among six estimators in all nine settings tested (4 500 simulations, Fig. 1d). With identical underlying covariance but unequal sampling noise, mean relative squared error was 0.733 without correction, 0.436 after subtracting sampling covariance and 0.247 with penalized REML.

Across 69 combinations of bank and cell class, estimated sampling variance tracked split-sample disagreement better than inverse nucleus count (median Spearman *ρ* = 0.972 versus 0.813, Supplementary Fig. 4a,b). Sampling 10 versus 100 microglial nuclei per donor from a common donor pool produced 16.4% apparent excess variance in the first group. Penalized REML reduced this to 3.5%. At ≥30 nuclei per donor, uncorrected estimates were closer to the full-sample reference (Supplementary Fig. 6).

After subtracting sampling covariance, microglia ranked first by the schizophrenia-to-control ratio of between-donor variance (2.06, 95% CI 0.92–4.60, *P* = 0.065, *q* = 0.834). No class passed false discovery rate correction. The ranking guided exploratory follow-up (Fig. 1e, Supplementary Fig. 1 and Supplementary Table 9). In a separate pathway screen, accounting for sampling error changed which differences in cross-cell correlations passed an exploratory threshold (Supplementary Fig. 2).

The microglial analysis included 65 980 nuclei from 271 donors. In three banks at a time, I used penalized REML to find the linear combination of five control-derived scores with the largest normalized excess variance in schizophrenia. This microglial axis gave each donor a single score (Fig. 1f). Only three genes ranked in the top ten by positive partial correlation in every fit. *PTPN2* ranked first or second, *TYMP* second to fifth and *SPP1* third to ninth (Fig. 1g).

In each held-out bank, I removed the three genes’ contributions from the score before testing each marker. Partial correlations ranged from 0.34 to 0.89 for *PTPN2* and 0.20 to 0.84 for *TYMP*. I focused on *SPP1* because its correlation remained high in every bank (0.69–0.76, Fig. 1h). The uncorrected estimator also recovered *SPP1* (Supplementary Table 6b).

### A microglial state defined without *SPP1* is more frequent in schizophrenia

To ask whether the donor-level signal reflected a distinct microglial state, I classified individual nuclei in a separate analysis. I withheld *SPP1* and clustered control nuclei from three banks using 700 variable genes. Each nucleus in the fourth bank was assigned to the nearer cluster center. Cluster A had higher *PTPN2* and lower *P2RY12* expression than cluster B in every training set (Fig. 2a).

**Figure 2.**
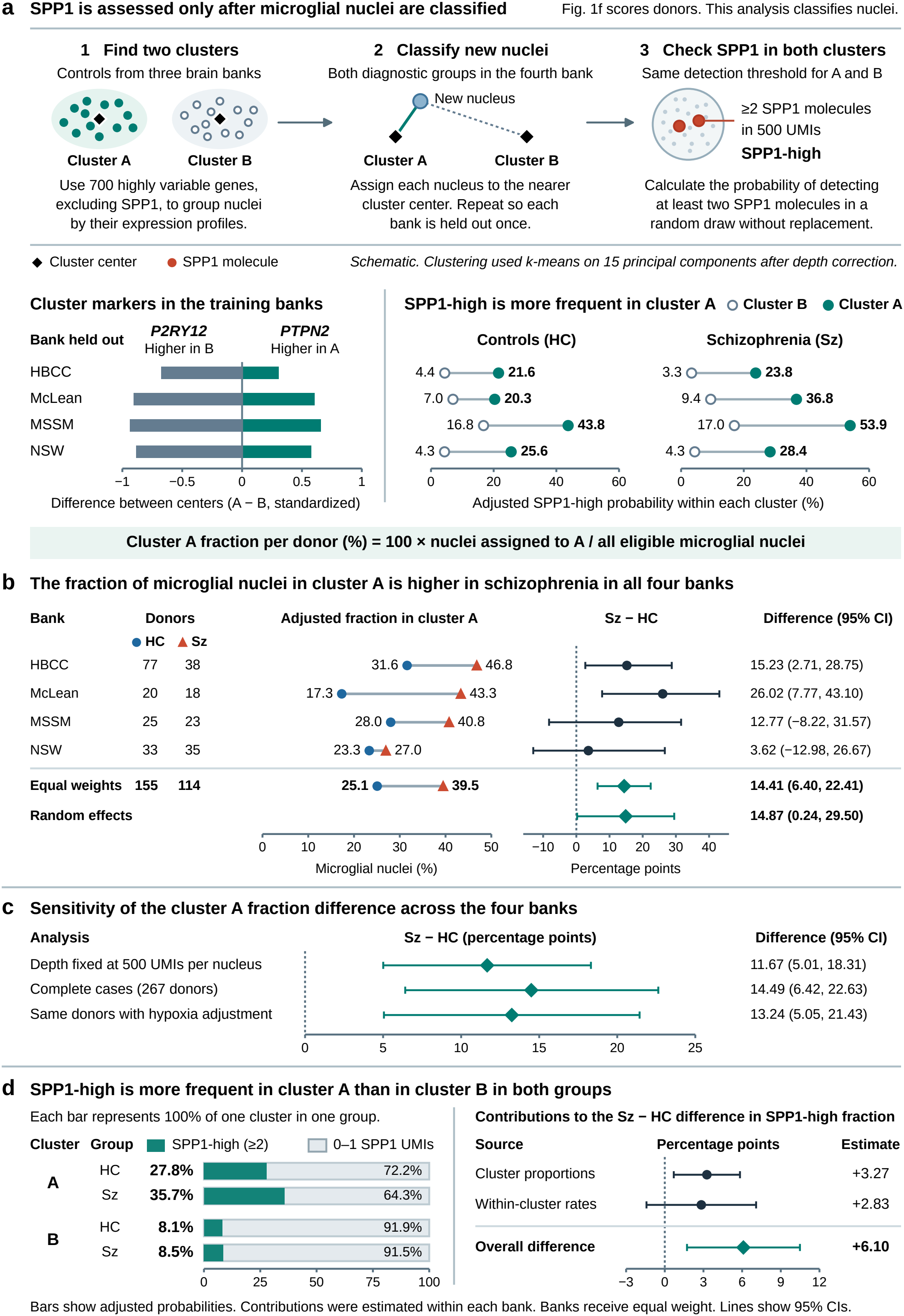
A microglial state learned without *SPP1* is more frequent in schizophrenia. **a**, Training centroids and held-out detection rates by cluster. Bars compare expression profiles. Paired points show rates in A and B by bank and diagnosis. **b**, Adjusted cluster A fractions and differences. **c**, Fixed depth and hypoxia sensitivity. **d**, Detection rates within clusters and decomposition of the *SPP1*-high difference. Pointwise 95% CIs use donor bootstrap within banks, modified Hartung–Knapp for random effects, donor jackknife for decomposition terms and wild bootstrap for other equal-bank estimates.

Depth and yield filters retained 65 837 microglial nuclei from 114 donors with schizophrenia and 155 controls. The adjusted fraction assigned to cluster A was higher in schizophrenia in every held-out bank, with differences ranging from 3.62 to 26.02 percentage points (Fig. 2b). With equal bank weights, adjusted fractions averaged 39.5% in schizophrenia and 25.1% in controls (difference 14.41 points, 95% CI 6.40–22.41, nominal *P* = 0.00055). The random-effects estimate across comparable banks was 14.87 points (95% CI 0.24–29.50, nominal *P* = 0.048).

The difference persisted at a fixed depth of 500 unique molecular identifiers (UMIs) per nucleus (11.67 points, 95% CI 5.01–18.31). In 267 donors with astrocytic profiles, adjustment for astrocytic hypoxia-related expression changed the estimate from 14.49 to 13.24 points (95% CI 5.05–21.43, Fig. 2c). With normalization fixed in training controls, all four estimates remained positive (Supplementary Table 10).

In PsychAD, the classifier trained outside Mount Sinai yielded a difference of 8.89 points (95% CI −4.55 to 22.03) among 48 donors with schizophrenia and 97 controls. The estimate remained positive but imprecise in the expanded sample (Supplementary Fig. 8).

After classification, I estimated each nucleus’s probability of yielding at least two *SPP1* molecules in a draw of 500 UMIs (*SPP1*-high). This probability was higher in cluster A than in B in every bank, both in schizophrenia (35.7% versus 8.5% on average) and in controls (27.8% versus 8.1%, Fig. 2a,d).

With equal bank weights, differences in cluster proportions accounted for 3.27 points (95% CI 0.70–5.83) of the 6.10-point increase in the overall *SPP1*-high fraction. Differences in within-cluster rates accounted for 2.83 points (95% CI −1.42 to 7.09). The direct contrast did not resolve which contribution was larger (within-cluster minus composition, −0.43 points, 95% CI −5.05 to 4.19, Fig. 2d and Supplementary Data 3, sheet D3.2).

### Cluster A is enriched for phagocytic and inflammatory markers

In all four banks, adjusted mean expression of *PTPN2*, *TYMP* and *SPP1* was higher in schizophrenia. Random-effects intervals for individual genes included zero. An exploratory three-gene score was higher by 0.44 standard deviations (95% CI 0.03–0.85, nominal *P* = 0.042, Holm-adjusted *P* = 0.085, Fig. 3a). In schizophrenia, 74% of excess joint detection of *PTPN2* and *SPP1* at the two-molecule threshold arose from differences between donors (Supplementary Table 7).

**Figure 3.**
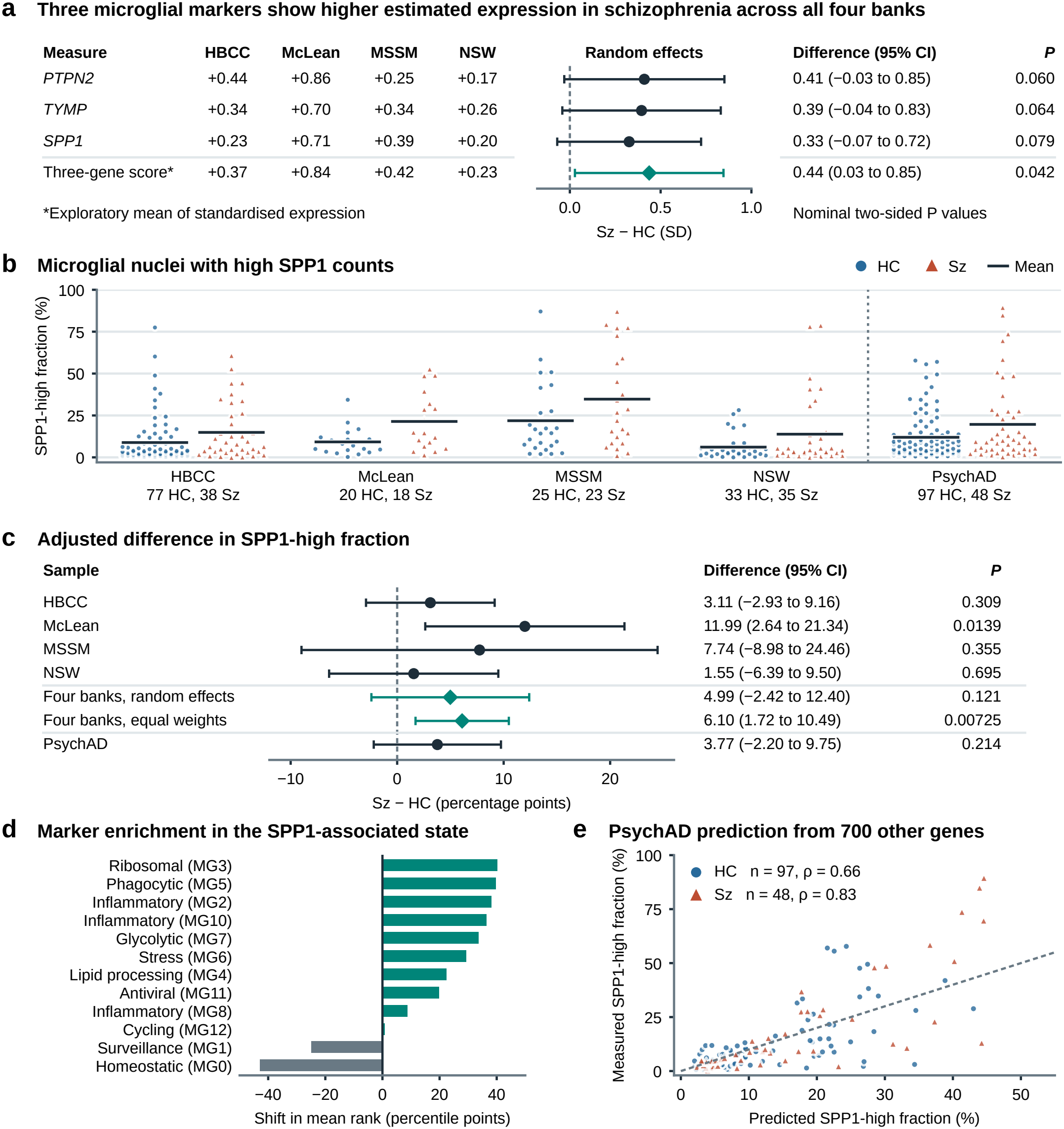
Microglial markers and depth-standardized *SPP1* detection. **a**, Standardized expression differences. **b**, Donor fractions and means. **c**, Adjusted differences. Panels a and c show nominal *P* values and 95% CIs. **d**, Marker ranks for cluster A versus B relative to 9,999 detection-matched permutations. Each gene was withheld from clustering for its test. **e**, Predicted versus observed donor fractions. The dashed line indicates equality. *ρ*, Spearman correlation.

Each donor’s *SPP1*-high fraction was the mean of the detection probabilities across all eligible microglial nuclei. This fraction was higher in schizophrenia in all four banks (Fig. 3b,c). The primary random-effects estimate across comparable banks was 4.99 percentage points (95% CI −2.42 to 12.40, *P* = 0.121). In the exploratory analysis with equal bank weights, adjusted fractions were 19.28% in schizophrenia and 13.18% in controls (difference 6.10 points, 95% CI 1.72–10.49, Holm-adjusted *P* = 0.0145, Supplementary Table 1). In PsychAD, the covariate-adjusted difference was 3.77 points (95% CI −2.20 to 9.75, *P* = 0.214).

Which other genes distinguished the two states? I compared expression within 190 donors who contributed at least ten nuclei per state. Each gene was evaluated against cluster assignments made without that gene. Phagocytic markers ranked 39.7 percentile points above detection-matched expectations and homeostatic markers 42.8 points below them (both *q* = 0.00032). Ribosomal and inflammatory markers were also enriched, whereas surveillance markers were depleted (Fig. 3d).

I next asked whether the expression of other genes could predict how often *SPP1* was detected at high levels. Using 130 controls outside Mount Sinai, I calibrated a continuous score from the 700 classifier genes against *SPP1*-high probabilities. Predicted and measured *SPP1*-high fractions were strongly correlated in PsychAD donors with schizophrenia (Spearman *ρ* = 0.83) and controls (*ρ* = 0.66, Fig. 3e).

### Higher cluster A fractions track lower astrocytic synaptic gene expression

Astrocytic synaptic program scores (SNAP-a) were lower in donors with a larger cluster A fraction. After adjustment for quality and sampling, partial correlations with equal bank weights were −0.57 in schizophrenia (113 donors, 95% CI −0.76 to −0.28) and −0.62 in controls (154 donors, 95% CI −0.80 to −0.36). The association recurred in 44 PsychAD donors with schizophrenia (*r* = −0.63, 95% CI −0.80 to −0.37, Fig. 4a).

**Figure 4.**
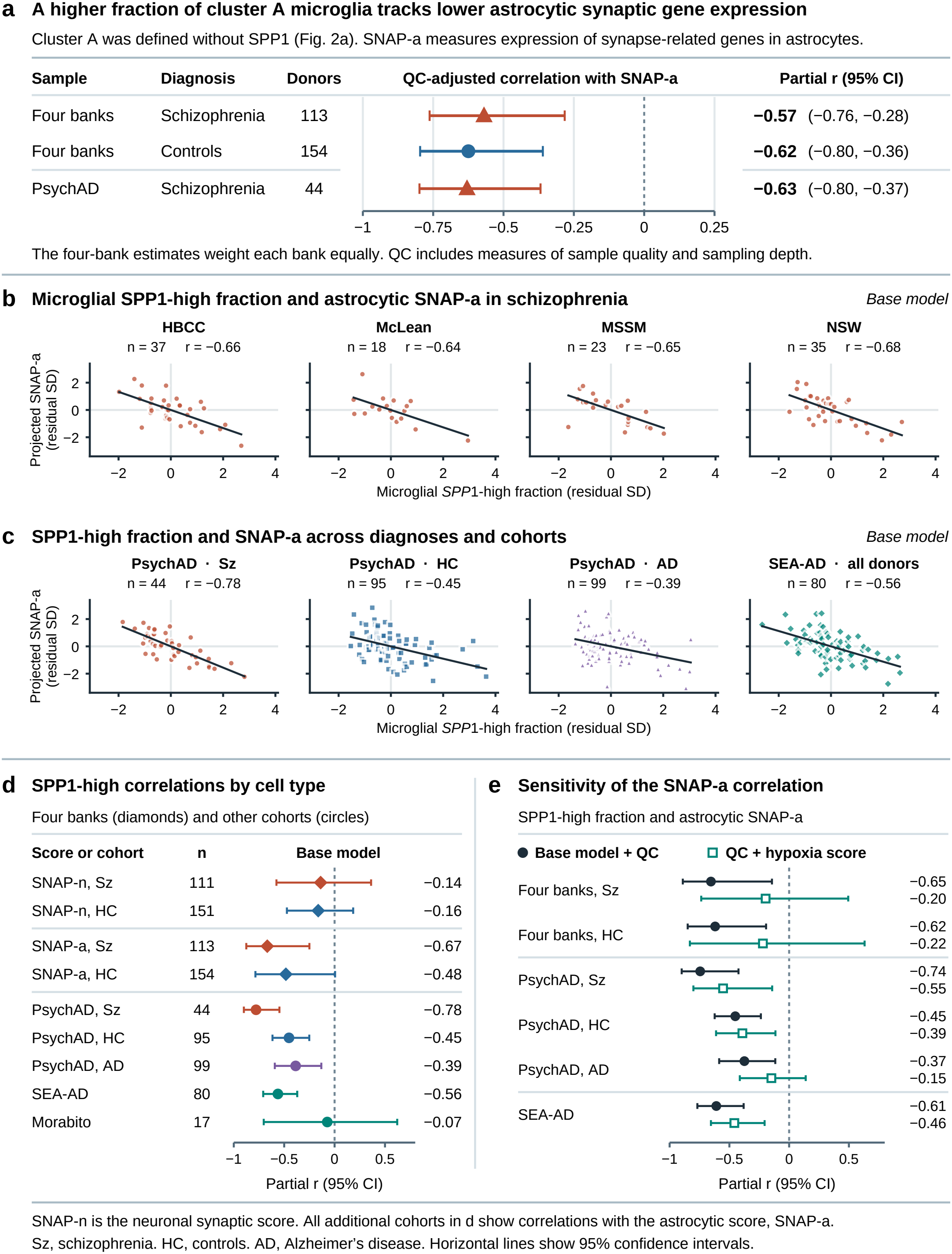
Microglial state and astrocytic synaptic gene expression across donors. **a**, Cluster A correlations adjusted for quality control (QC) covariates. **b,c**, Donor residuals and fitted lines for *SPP1*-high and SNAP-a. **d**, Partial correlations with neuronal and astrocytic scores. Diamonds indicate random effects. AD, Alzheimer’s disease. **e**, Matched quality and hypoxia models. Intervals show pointwise 95% CIs.

I estimated the main direction of covariation between these two measures in controls. In each held-out bank, the schizophrenia group shifted along this axis toward higher cluster A fractions and lower SNAP-a (0.56 projection units, 95% CI 0.12–1.01, Holm-adjusted *P* = 0.026). Quality and hypoxia adjustment attenuated the shift to 0.29 units (95% CI −0.14 to 0.73, Supplementary Fig. 7a–c and Supplementary Data 3, sheet D3.14).

For *SPP1*-high and SNAP-a in schizophrenia, base-model correlations ranged from −0.68 to −0.64 (Fig. 4b). The random-effects estimate was −0.67 (95% CI −0.88 to −0.25, *P* = 0.019, *q* = 0.076 across 12 tests), versus −0.14 for neuronal SNAP-n (paired *P* = 0.099). Inverse associations with SNAP-a extended to PsychAD schizophrenia (*r* = −0.78), controls (−0.45) and Alzheimer’s disease (−0.39), and to SEA-AD (−0.56, Fig. 4c,d). The schizophrenia–control difference in correlations was inconclusive across four banks (*P* = 0.26, Supplementary Table 2 and Supplementary Fig. 9a). In PsychAD alone, it weakened after quality adjustment (base *P* = 0.025, *q* = 0.037, quality-adjusted *P* = 0.094, Supplementary Table 3a).

After mutual adjustment, *SPP1*-high had the most negative pooled correlation of the three markers in schizophrenia (*r* = −0.53, Holm-adjusted *P* = 0.149). In PsychAD donors with schizophrenia, continuous *SPP1* and *TYMP* expression both tracked lower SNAP-a (*r* = −0.52 and −0.40, Holm-adjusted *P* = 0.0098 and 0.039, Supplementary Fig. 9b and Supplementary Table 8).

Refitting the microglial axis in Fig. 1f without all three markers preserved its inverse association with SNAP-a in schizophrenia (four banks *r* = −0.72, PsychAD *r* = −0.76, Supplementary Fig. 4c). Among 232 lifespan controls, the correlation was −0.63, with no clear age dependence (*P* = 0.77, Supplementary Fig. 5).

Adding astrocytic hypoxia scores to quality-adjusted models attenuated the four-bank schizophrenia correlations for cluster A (−0.57 to −0.28) and *SPP1*-high (−0.65 to −0.20).

Attenuation was smaller in PsychAD (−0.63 to −0.56 and −0.74 to −0.55, respectively, Fig. 4e and Supplementary Fig. 7e). Attenuation was greatest at Mount Sinai and New South Wales. In the *SPP1*-high analysis, measured covariates explained 91.7% and 55.8% of hypoxia score variance, respectively (Supplementary Fig. 3, Supplementary Fig. 9c and Supplementary Table 11).

### Spatial transcriptomics localizes peak *SPP1* expression to white matter

I mapped *SPP1* and *CD44* expression across 279 806 spots in prefrontal cortex from 63 donors (32 with schizophrenia and 31 controls, Fig. 5a). *SPP1* expression increased toward the gray–white matter boundary. Relative to the cortical mean, it was 0.36 within-section standard deviations higher in the transition zone (95% CI 0.31–0.42) and 0.45 higher in white matter (95% CI 0.34–0.57, 53 donors with sufficient white matter coverage, Fig. 5b).

**Figure 5.**
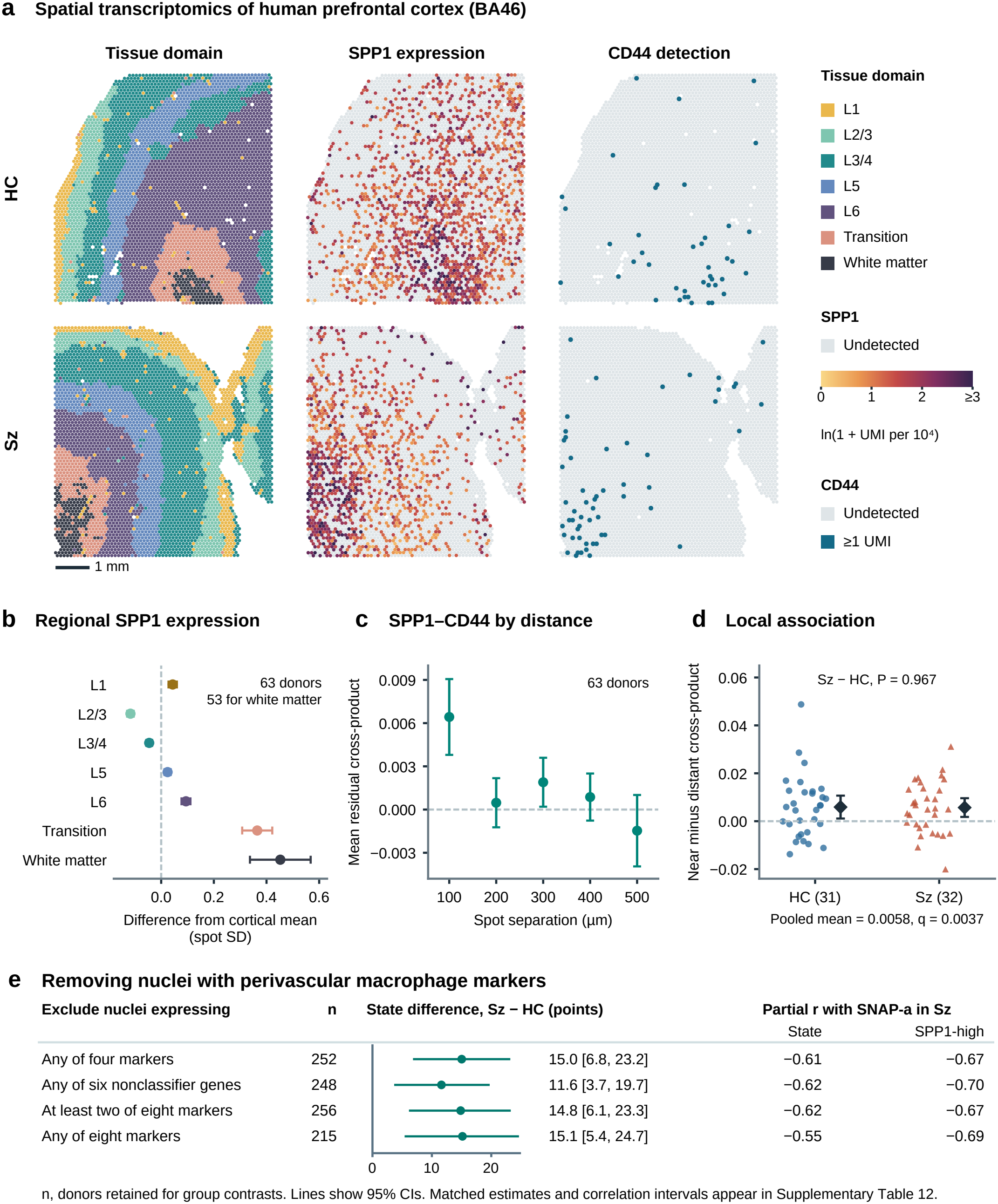
Anatomical localization and sensitivity to macrophage markers. **a**, Representative sections from Brodmann area 46 [25]. Scale bar, 1 mm. **b**, Adjusted expression relative to cortex. **c**, Within-domain residual products by distance. **d**, Near minus distant products per donor. Diamonds show means. Bars in b–d show 95% CIs. **e**, Matched nuclear analyses after marker exclusion.

Within the same tissue domain, *SPP1* expression covaried slightly more strongly with expression of *CD44*, an osteopontin receptor gene, at approximately 100 µm than at 300–500 µm. The mean difference in standardized cross-products was 0.0058 (95% CI 0.0028–0.0088, *q* = 0.0037). The estimated schizophrenia–control difference was −0.00013 (95% CI −0.00656 to 0.00629, *P* = 0.967, Fig. 5c,d). For the spatial proxy of microglial state, the mean across donors was 0.0015 (95% CI −0.0005 to 0.0034) and the schizophrenia–control difference was −0.00393 (95% CI −0.00802 to 0.00015, Supplementary Table 4a).

The mixed-cell spots left the cellular source of *SPP1* unresolved. I therefore returned to the single-nucleus data to test whether nuclei expressing perivascular macrophage markers accounted for the cluster A difference. Removing nuclei expressing *MRC1*, *CD163*, *F13A1* or *LYVE1* left 36 628 nuclei from 252 donors. In these donors, the difference changed from 15.41 to 15.02 percentage points (95% CI 6.82–23.20). Among 106 donors with schizophrenia, the cluster A correlation with SNAP-a remained −0.61 and the *SPP1*-high correlation changed from −0.70 to −0.67 (Fig. 5e).

The cluster A difference persisted after excluding nuclei expressing any of six markers absent from the classifiers (11.61 points, 95% CI 3.65–19.73) or any of eight markers (15.15 points, 95% CI 5.41–24.66). The eight-marker filter retained 215 donors, with a less precise correlation between cluster A frequency and SNAP-a in schizophrenia (*r* = −0.55, 95% CI −0.88 to 0.13, Supplementary Table 12).

### Cluster A accounts for the *SPP1*-high excess in schizophrenia

In the broader PsychAD sample, the overall *SPP1*-high fraction did not clearly distinguish Alzheimer’s disease from schizophrenia (300 versus 75 donors, difference −1.33 percentage points, 95% CI −6.36 to 3.70). The atlas-defined *GPNMB*-associated subtype contributed 2.46 points more in Alzheimer’s disease (95% CI 1.50–3.43, *q* = 0.000012, Supplementary Table 5b). This difference persisted in 60 matched pairs but fell to 0.31 points after adjustment for Alzheimer pathology (Fig. 6a–c). Compared with 146 controls, donors with schizophrenia had lower homeostatic scores (−0.51 SD, *q* = 0.020), whereas those with Alzheimer’s disease had higher lipid-associated scores (+0.78 SD, *q* < 0.001, Fig. 6d).

**Figure 6.**
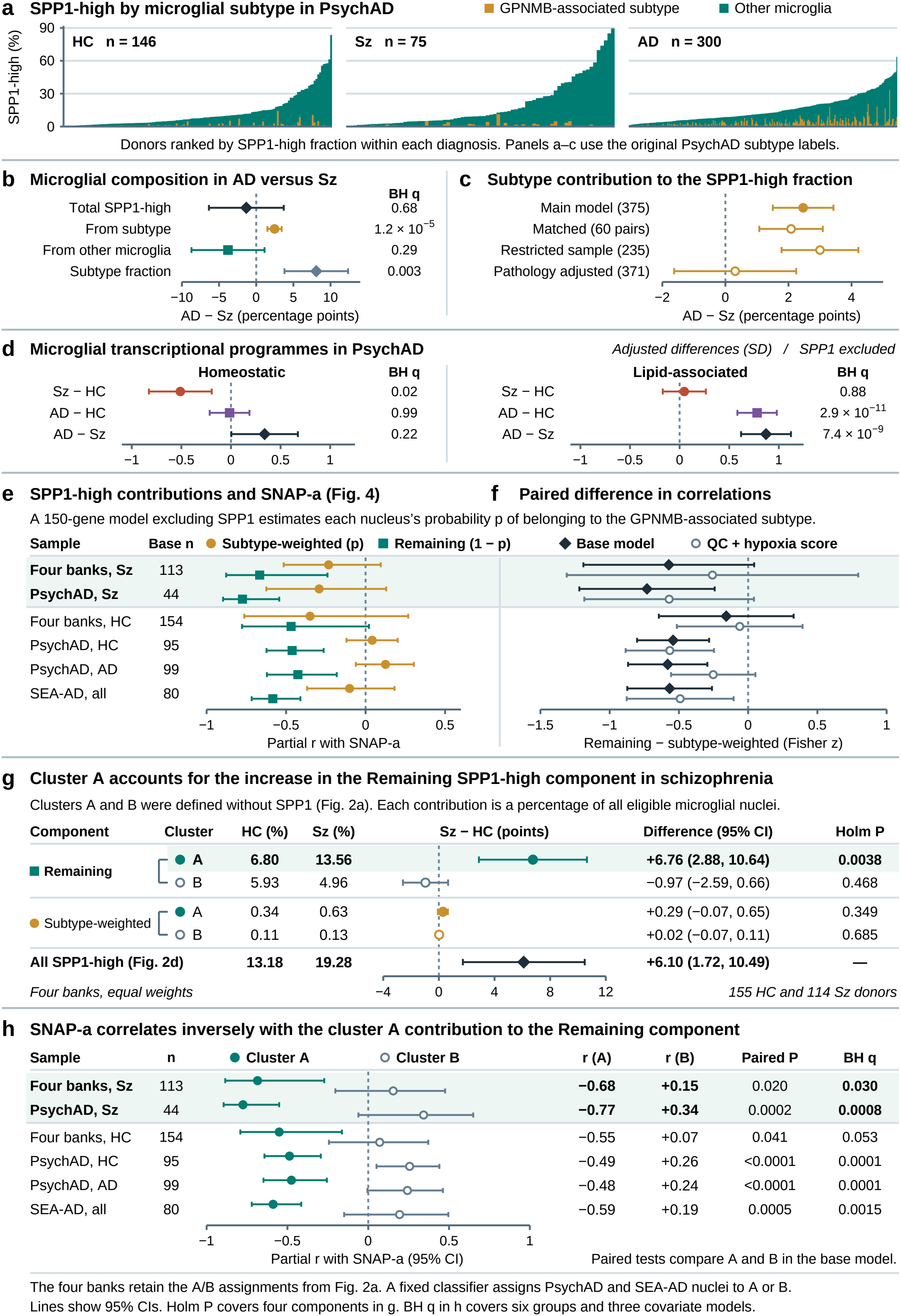
The SPP1-high increase in schizophrenia is concentrated in cluster A. **a**, PsychAD donors ranked within diagnosis. Gold indicates the *GPNMB*-associated subtype. **b–d**, Subtype contributions, sensitivity analyses and standardized program scores. **e,f**, Component correlations with SNAP-a and paired Fisher-scale differences. Subtype and remaining components use weights *p* and 1 − *p*, respectively. **g**, Contributions relative to all eligible microglial nuclei. Holm correction covers four contrasts. **h**, Correlations within the remaining component. Benjamini–Hochberg correction covers 18 paired tests. Lines show pointwise 95% CIs.

A 150-gene classifier excluding *SPP1* estimated the probability (*p*) of subtype membership for each nucleus. I weighted *SPP1*-high probabilities by *p* for the subtype component and by 1 − *p* for the remaining component. The remaining component correlated more negatively with SNAP-a than the subtype component in the four-bank schizophrenia sample (*r* = −0.67 versus −0.23, paired *P* = 0.060), PsychAD schizophrenia (−0.77 versus −0.29, *q* = 0.0096) and PsychAD Alzheimer’s disease (−0.43 versus +0.13, *q* = 0.00070, Fig. 6e,f and Supplementary Table 5e).

I subdivided both components by the clusters in Fig. 2, retaining all eligible microglial nuclei as the denominator. Across the four banks, cluster A’s contribution to the remaining component was nearly twice as large in schizophrenia as in controls (13.56% versus 6.80%, equal-bank difference 6.76 points, 95% CI 2.88–10.64, Holm-adjusted *P* = 0.0038, Fig. 6g). The lower contribution from cluster B (−0.97 points) partly offset this increase. The cluster A contrast was less precise under random effects (5.47 points, 95% CI −1.50 to 12.45) and in PsychAD (3.83 points, 95% CI −2.78 to 10.43, Supplementary Fig. 10a).

Cluster A accounted for 74.8% of the remaining *SPP1*-high component in schizophrenia and 54.5% in controls. This 20.37-point difference exceeded the shift in cluster A’s share of all remaining weight by 5.69 points (95% CI −4.71 to 16.10, Supplementary Fig. 10b).

Within this component, the contributions from A and B differed in their correlations with SNAP-a in schizophrenia across the four banks (*r* = −0.68 versus +0.15, paired *q* = 0.030) and PsychAD (−0.77 versus +0.34, *q* = 0.0008, Fig. 6h). Both contrasts persisted after quality adjustment and weakened with hypoxia adjustment. For within-cluster rates, the correlations were similar in the four banks (106 donors, −0.61 versus −0.55, paired *P* = 0.753, Supplementary Fig. 10c,d).

Cluster A accounted for the four-bank *SPP1*-high excess and tracked lower astrocytic synaptic gene expression in both schizophrenia samples.

## Discussion

The excess of *SPP1*-high microglial nuclei in schizophrenia was concentrated in a state I identified in controls without using *SPP1*. This state, cluster A, was more frequent in schizophrenia in every brain bank. Averaging the four banks equally, I estimated that two in five microglial nuclei in schizophrenia belonged to cluster A, compared with one in four in controls (Fig. 2b). In both groups, donors with a larger cluster A fraction had lower astrocytic synaptic program scores (SNAP-a) [4]. The group difference followed a pattern of glial covariation already present in controls (Fig. 4a and Supplementary Fig. 7).

A shift in state frequencies could help explain the lower expression of mature microglial markers reported in schizophrenia [7]. Within donors, cluster A showed lower expression of homeostatic and surveillance genes and higher expression of phagocytic and inflammatory genes than cluster B (Fig. 3d). Enrichment of cluster A would therefore lower average homeostatic gene expression even if expression within each state were unchanged. For *SPP1*, the estimates suggest that both state frequencies and detection rates within states contribute, with no clear evidence that either predominates (Fig. 2d).

*SPP1* marks a microglial program shared across neurodegenerative disorders [15]. Does high *SPP1* expression have the same cellular basis in schizophrenia? The overall *SPP1*-high fraction showed no clear difference between schizophrenia and Alzheimer’s disease in PsychAD, yet *GPNMB*-associated microglia contributed more in Alzheimer’s disease. This difference narrowed after adjustment for Alzheimer pathology (Fig. 6a–d). In both disorders, the inverse association with SNAP-a was strongest in the remaining component, which downweights likely members of the *GPNMB*-associated subtype (Fig. 6e,f).

Across the four banks, cluster A’s contribution to this remaining component was nearly twice as large in schizophrenia as in controls (13.56% versus 6.80% of all eligible microglial nuclei, Fig. 6g). In both schizophrenia samples, only the contribution from cluster A correlated inversely with SNAP-a (Fig. 6h). Each contribution reflects both the abundance of the state and the probability of high *SPP1* detection within it. When I examined rates within clusters, both A and B showed inverse correlations with SNAP-a (Supplementary Fig. 10d). The concentration of the signal in cluster A therefore appears to depend in part on how common this state is.

Donor-specific sampling variances predicted disagreement between split samples better than nuclear yield alone. Modeling this uncertainty improved covariance estimation when yields were low and uneven (Fig. 1d and Supplementary Figs. 4 and 6). The screen prioritized microglia, although no cell class passed correction for multiple testing. Conventional estimators also recovered *SPP1*. Even after I removed all three candidate genes from the score, *SPP1* tracked the microglial axis closely in every held-out bank (Fig. 1h).

The equal-bank estimates describe the four collections studied here. In the primary random-effects analysis, the interval for the overall *SPP1*-high difference included zero (Fig. 3c), as did the corresponding interval for cluster A’s contribution in the exploratory analysis (Supplementary Fig. 10a). The two clusters may divide a continuum, and their frequencies do not measure absolute cell numbers. In PsychAD, the inverse association with SNAP-a recurred, but the group difference in cluster A frequency remained imprecise (Supplementary Fig. 8). Possible donor overlap with Mount Sinai limits claims of independent replication.

What might change at prefrontal synapses? Phagocytic gene expression cannot establish excessive pruning. Patient-derived models show increased synaptic engulfment [5], whereas a study of adult postmortem cortex found no clear increase [6]. Microglia also regulate the plasticity of surviving synapses. Tajiri and colleagues [30] found that, as mice matured, prefrontal microglia acquired the ability to restrain activity-induced spine enlargement.

Noradrenaline lifted this restraint through microglial cAMP signaling. The human data show no clear age dependence of glial covariation in controls (Supplementary Fig. 5). They suggest testing whether noradrenaline’s effect on spine enlargement varies with microglial state and astrocytic expression of synaptic support genes.

Anatomy could contribute to the association across donors. In mouse models of Alzheimer’s disease, perivascular osteopontin promotes synaptic engulfment [14], and a preprint implicates the osteopontin receptor CD44 in astrocytic lipid accumulation near plaques [31]. In human prefrontal tissue, *SPP1* peaked in white matter. Local covariation of *SPP1* and *CD44* transcripts was weak and similar across diagnoses (Fig. 5). Removing nuclei expressing perivascular macrophage markers preserved the cluster A difference. Deeper dissections could still sample both *SPP1*-rich myeloid populations and astrocytes with lower SNAP-a.

Adjustment for astrocytic hypoxia-related expression had little effect on the group difference in cluster A frequency. It weakened the association with SNAP-a substantially in the four banks and less in PsychAD (Supplementary Fig. 7e). The *SPP1*-high association weakened at both Mount Sinai and New South Wales despite different degrees of collinearity with quality measures (Supplementary Fig. 9c). The hypoxia score could capture effects of terminal illness or tissue handling [32, 33], or a shared biological stress response. I could not adjust for agonal state, cause of death, smoking or antipsychotic exposure (Supplementary Table 11).

Schizophrenia was associated with a shift toward an existing *SPP1*-enriched microglial state linked to lower astrocytic synaptic gene expression. If the association is local, astrocytes near cluster A microglia should express fewer synapse-related transcripts than those near cluster B in the same donor and cortical layer, at matched distances from vessels and white matter.

## Acknowledgements

I thank the donors, families, brain banks and investigators who shared data and reference signatures. The Japan Science and Technology Agency (JST FOREST, JPMJFR241L) and the Japan Society for the Promotion of Science (JSPS KAKENHI, 26K09496) supported Y.I.

## Author contributions

Y.I. conceived the study, developed the methods, analyzed and interpreted the data, prepared the figures and wrote the manuscript.

## Data availability

Supplementary Methods list source datasets and access terms. Supplementary Tables 1–12, Figure_Data.xlsx and Supplementary_Data_3.xlsx provide aggregate results.

## Code availability

Analysis_Code.zip contains scripts and aggregate checks. Refitting requires source data, donor linkage and harmonized inputs.

## Use of generative AI

OpenAI ChatGPT and Codex, including GPT-6 in Codex, assisted with statistical design, programming, analysis, plotting and editing. The author takes responsibility for the manuscript.

## Supplementary information

The accompanying PDF contains the Supplementary Methods, Supplementary Tables 9–12 and Supplementary Figures 1–10 with legends. Supplementary Tables 1–8 are provided in Supplementary_Tables.xlsx.

