## Supplementary_Information for "An *SPP1*-enriched microglial state and reduced astrocytic synaptic gene expression in schizophrenia"


**Yusuke Iino, MD, PhD**
International Institute for Integrative Sleep Medicine (WPI-IIIS), University of Tsukuba, Japan
iino.yusuke.gf@u.tsukuba.ac.jp


#### Supplementary Methods and Tables



| | |
|---|---|
| **pp. 1–17** | Study design, statistical models, sensitivity analyses and source datasets |
| **Table S9** | Study design and reuse of donors |
| **Table S10** | Transfer and precision of cluster A estimates |
| **Table S11** | Hypoxia and clinical covariate availability |
| **Table S12** | Excluding nuclei with perivascular markers |



#### Supplementary Figures



| | |
|---|---|
| **Fig. S1** | Transcriptional variation across 19 prefrontal cell classes |
| **Fig. S2** | Sampling error and the cross-cell association screen |
| **Fig. S3** | Adjustment for astrocytic hypoxia-related expression by bank |
| **Fig. S4** | Sampling precision and refitting the microglial axis without three markers |
| **Fig. S5** | Glial expression across the lifespan and age-adjusted differences |
| **Fig. S6** | Sampling uncertainty at low microglial nuclear counts |
| **Fig. S7** | Projection onto a glial covariation axis learned in controls |
| **Fig. S8** | Microglial cluster A fractions in PsychAD |
| **Fig. S9** | Sensitivity of microglial associations with SNAP-a |
| **Fig. S10** | Sensitivity of the cluster A and B analyses in Fig. 6 |



#### Accompanying files

| | |
|---|---|
| **Supplementary_Tables.xlsx** | Supplementary Tables 1–8 |
| **Figure_Data.xlsx** | Aggregate data for the main and supplementary figures |
| **Supplementary_Data_3.xlsx** | Additional analyses of microglial states and glial variation |
| **Analysis_Code.zip** | Analysis scripts, aggregate outputs and verification code |

Select a section, table or figure above to open it. References follow the numbering in the article.

### Supplementary Methods

#### Human tissue and study design

I reanalyzed public human postmortem data. The source studies [10–13, 19–25] describe consent, tissue collection, diagnosis and ethics oversight. I used the supplied diagnoses and sex annotations, recruited no participants and made no attempt to identify donors. The primary comparison was schizophrenia (Sz) versus controls (HC). Eligibility depended on coverage. There was no experimental allocation or blinding.

The Human Brain Collection Core (HBCC) sampled dorsolateral prefrontal cortex, McLean and Mount Sinai (MSSM) sampled prefrontal cortex, and New South Wales (NSW) sampled orbitofrontal cortex [10–13]. I harmonized cell annotations across banks, retaining finer neuronal classes where possible. I analyzed each bank separately to accommodate differences in dissections and assays. Donors contributed to analyses for which they had the required cell populations and covariates. Donors were the units of inference, including in spatial analyses.

In the initial screen, I estimated covariance by corrected moments. I developed the regularized estimator subsequently and reassessed markers in the same collections. The screen, the donor axis and the nucleus classifier therefore address distinct questions. The analysis order and sample reuse are summarized in Supplementary Table 9. Omitted-bank results assess transfer after the exploratory selection of microglia. Some donors may also have contributed to the published synaptic program weights. I analyzed additional resources separately when I could not exclude overlap.

#### Learning five factors from incomplete cell-class profiles

I summed unique molecular identifiers (UMIs) within each donor and cell class represented by at least 20 nuclei. I calculated $\log_2(1 + \text{counts per million})$ with the total UMI count as denominator, including genes excluded from the model. For each held-out bank, I used only controls in the three training banks to learn the five factors. Symbol filters removed mitochondrial, ribosomal protein, hemoglobin and selected sex-linked transcripts, leaving 16 520 of 16 625 shared genes.

For each class, the reference was the first training bank with at least ten eligible controls in the order MSSM, HBCC, McLean and NSW. Genes required a mean of at least 10 counts per million and detection in at least 80% of those controls. For microglia, 2 688 genes passed with MSSM as reference and 8 686 with HBCC when MSSM was held out (Fig. 1f). I omitted training blocks with fewer than ten controls.

Within each training bank and class, I regressed expression on an intercept, age, sex, postmortem interval, log nuclear yield and log mean UMI depth. I aligned donors across the residual expression blocks, with separate columns for each gene–class combination. I initialized missing blocks at zero and alternated rank-five singular value decomposition with replacement of missing entries by 0.65 times their low-rank reconstruction. Observed entries stayed fixed. Iteration stopped at relative change below $10^{-5}$ in the donor Gram matrix. Each class contributed the corresponding rows of the right singular vectors as gene weights. I projected only observed profiles for all diagnostic comparisons. This procedure permits incomplete coverage but cannot correct selection associated with missing tissue or low nuclear yield.

#### Donor covariance and nuclear sampling uncertainty

Let $y_i$ denote the vector of five scores for donor $i$. The design vector $x_i$ included an intercept, diagnosis, age, sex, postmortem interval, log nuclear yield and log mean UMI depth. Within each bank and cell class, I used the conditional moments

$$\mathrm{E}(y_i \mid x_i) = B^{\mathrm{T}} x_i \qquad \text{and} \qquad \mathrm{Cov}(y_i \mid x_i) = G_{g(i)} + V_i.$$

$G_{g(i)}$ describes residual variation among donors with the same diagnosis. $V_i$ estimates sampling error within donor $i$. I treated donors as independent. For each deletion of one nucleus or one group of nuclei, I renormalized the remaining counts and projected them with fixed gene weights. With $m$ deletions and $d_{ij}$ the jth deletion score minus the donor’*s* mean deletion score, the jackknife estimate was

$$V_i = [(m - 1)/m] \, \Sigma_j \, d_{ij} d_{ij}^{\mathrm{T}}.$$

This estimate conditions on the fitted gene weights. It cannot capture errors shared by all nuclei from one donor, including effects of tissue handling.

#### Cell-class screen and repeated selection

The initial screen used single-nucleus deletion. Let $P$ be the orthogonal projection off the design, $r_i$ the residual score vector and $\mathrm{A}$ the donor-by-diagnosis indicator matrix. The residual outer products satisfy

$$\mathrm{E}(r_i r_i^{\mathrm{T}}) = \Sigma_j \, P_{ij}^2 \, [G_{g(j)} + V_j].$$

I subtracted the sampling contribution, summed by diagnosis and solved two linear equations per covariance entry. The coefficient matrix was $\mathrm{A}^{\mathrm{T}}\mathrm{QA}$, where $Q_{ij} = P_{ij}^2$. For a pair of score coordinates, let $\mathrm{c}$ contain the products of the corresponding residuals and $\mathrm{v}$ the matching entries of $V_i$. The two group estimates were the entries of the vector below.

$$(A^{\mathrm{T}}\mathrm{QA})^{-1} A^{\mathrm{T}}(\mathrm{c} - \mathrm{Qv})$$

The uncorrected estimator set $V_i$ to zero. I ranked classes by the ratio of traces, schizophrenia divided by control (Fig. 1e and Supplementary Fig. 1). I required positive traces in the full fit and every donor deletion in at least two banks. I pooled log ratios with donor jackknife errors, Paule–Mandel heterogeneity and modified Hartung–Knapp inference [16], then back-transformed. Benjamini–Hochberg adjustment covered 19 classes.

For the ranking sensitivity analysis, I omitted one bank, relearned the factors for each remaining bank using controls in the other two, and repeated the ranking with 16 deletion groups. At least two valid banks were required under each covariate model (Supplementary Table 6).

#### Regularized covariance estimation

For the microglial axis I estimated $V_{\mathrm{i}}$ by deleting each of 16 approximately equal nuclear groups. Corrected moments can have negative eigenvalues. I therefore fitted positive-definite residual covariance matrices by minimizing the Gaussian restricted negative log likelihood with the following penalty for each group matrix $G$, where $d = 5$ and $T$ is common to both groups within a bank.

$$(5/2)\,[\mathrm{tr}(G^{-1}T) - d + \log\det(G) - \log\det(T)]$$

I truncated negative eigenvalues of the corrected moments at zero. I averaged the resulting matrices using the group sums of the diagonal of $P$ as weights. The target $T$ combined 90% of this average with 10% isotropic covariance. The isotropic variance was the mean eigenvalue of the average, bounded below by the larger of 1% of the mean uncorrected variance and $10^{-12}$. The penalty corresponds to five additional observations per group with second moment $T$. In coordinates whitened by $T$, I parameterized each matrix as $\mathrm{LL}^{\mathrm{T}} + 10^{-7}\mathrm{I}$ and optimized by L-BFGS-B, treating $T$ and $V_{\mathrm{i}}$ as fixed.

#### Microglial axis and held-out marker correlations

For each three-bank fit, let $G$ denote penalized estimates and $S$ uncorrected moment estimates. In training bank $b$ I calculated

$$D_{\mathrm{b}} = (G_{\mathrm{Sz,b}} - G_{\mathrm{HC,b}}) / [\mathrm{tr}(S_{\mathrm{Sz,b}}) + \mathrm{tr}(S_{\mathrm{HC,b}})].$$

The leading unit eigenvector $w$ of the equally weighted mean of $D_{\mathrm{b}}$ maximizes the average normalized variance difference. I oriented $w$ toward a nonnegative mean standardized diagnostic contrast across training banks. The scalar $\mathrm{A}_{\mathrm{i}} = w^{\mathrm{T}}y_{\mathrm{i}}$ is the microglial axis score. Figure 1c illustrates covariance for two scores. The projection in Fig. 1f uses all five scores.

I regressed gene expression and the axis score separately on the same design, including diagnosis. I correlated the two sets of residuals across donors in each training bank and ranked genes by the equal-bank mean of the Fisher-transformed Pearson correlations (Fig. 1g). The ranking measures alignment with the axis. It does not test each gene for a difference in variance between diagnoses. I identified genes in the top ten in all four rankings. In each held-out bank I subtracted the fitted contributions of *PTPN2*, *TYMP* and *SPP1* together, keeping all weights fixed. I correlated the adjusted score with each gene under the same design (Fig. 1h). Intervals used donor jackknife errors on the Fisher scale with a $t$ reference and $n - 2$ degrees of freedom. All four rankings informed marker selection.

#### Simulations and precision checks

I compared uncorrected moments, sampling-corrected moments, corrected moments with negative eigenvalues set to zero, the latter shrunk toward $T$, unpenalized REML and penalized REML (Fig. 1d). The direct shrinkage comparator gave $T$ weight $5/(5 + \nu)$, with $\nu$ the group sum of the diagonal of $P$.

I ran 500 replicates in each of nine settings, omitting each bank 125 times. I retained empirical design matrices and scaled the microglial sampling covariance templates by each bank’*s* mean corrected variance. Control covariance had randomly rotated eigenvalues of 1.7, 1.2, 0.8, 0.75 and 0.55. I added variance along a common random unit vector in schizophrenia. Reference settings used 0, 0.6 or 2 units. Each of three further conditions used 0 or 2 units.

The reference condition used Gaussian residuals. The unequal-noise condition added heterogeneous sampling variance in an orthogonal direction, with expectations of 0.08 in controls and 1.73 in schizophrenia. In the misspecified condition I retained the unequal noise but halved the reported sampling matrices for schizophrenia only. In the heavy-tailed condition I used covariance-matched $t$ residuals with five degrees of freedom, extended covariates and no extra directional noise. All three nonreference conditions used scaled Wishart sampling covariance estimates with 15 degrees of freedom. I divided the summed squared Frobenius errors across diagnoses by the summed squared norms of the true matrices, then averaged across training banks and replicates.

#### Within-donor splits and resampling

I split nuclei into near halves 40 times per donor, holding weights fixed. I scaled the mean squared distance between the scores by the product of the two sizes divided by squared total yield. I correlated this disagreement with $\mathrm{tr}(V_i)$ and inverse yield across donors by Spearman rank within each bank and class. For microglia I also estimated sampling variance in one half and disagreement in the other, omitting a random nucleus at odd yields. I summarized ten random partitions per bank (Supplementary Fig. 4a,b).

I resampled 10, 20, 30, 50 or 100 nuclear score vectors per donor with replacement 100 times, fixing the design and marker-masked projections. Sampling covariance was sample covariance divided by draw size. Relative squared errors used the uncorrected full-sample covariance as reference. I included a penalized fit with $V_i$ set to zero to distinguish the effect of regularization from that of modeling sampling error. Separately, I sampled both groups with replacement from one donor pool per bank, retaining group sizes and only an intercept and diagnosis. Over 150 repeats at 10/100, 10/10 and 100/10 nuclei, I divided the trace difference by the trace of the covariance of full donor means (Supplementary Fig. 6).

#### Classification of individual microglial nuclei

I fitted the nuclear classifiers separately from the donor axis. The starting sample included 65 980 nuclei from 271 donors. The binary A/B label came from proximity to a centroid in the space of nuclear expression profiles. No threshold was applied to a donor’*s* microglial axis score. I assigned the shared genes randomly to two sets using the NumPy default generator (seed 6012) and applied the symbol exclusions. For the state comparison I used the set without *SPP1*. Within each training bank I drew 80 nuclei per control donor, with replacement only if fewer than 80 were available (seed 123).

For each gene, I multiplied the pooled training-control transcript fraction in a bank by each sampled nucleus’s depth to obtain its expected count $\mu$. I divided the count residual by $\sqrt{(\mu + \mu^2/100 + 10^{-7})}$, clipped it at ±8 and summed its squares over nuclei. I selected 700 genes by mean percentile rank across the three training banks, repeating selection in each fold.

Within bank I regressed ln(1 + counts per 10 000) on an intercept, log depth and squared log depth. I divided residuals by their standard deviations, floored at 0.18, and clipped at ±5. On pooled training controls I fitted 15 principal components (randomized decomposition, seed 51) and two $k$-means centroids (ten starts, seed 42). Each nucleus in the fourth bank was assigned to the nearer centroid in this space (Fig. 2a). Local normalization used all target nuclei without diagnosis. For fixed normalization, I used the depth regression and residual scales from the pooled training controls. To compare these rules, I fitted both diagnostic models to the same stratified donor bootstrap samples (Supplementary Table 10).

To reproduce the archived assignments, I labeled as A the cluster with a positive mean adjusted Sz minus HC difference in frequency across the three training banks. In every fold, its back-projected centroid showed higher *PTPN2* and lower *P2RY12* expression than the other centroid. *PTPN2* was eligible for feature selection. Held-out diagnoses played no role in labeling or assignment.

#### Eligibility and depth sensitivity

For donor fractions, 65 871 nuclei met the 500-UMI threshold. Requiring at least 20 such nuclei per donor retained 65 837 nuclei from 269 donors (114 schizophrenia, 155 controls). I averaged the indicators of membership in A within donor. To fix depth, I averaged four classifications after subsampling 500 UMIs per nucleus with the classifier held fixed. For the hypoxia sensitivity analysis I fitted both models in the same 267 donors with astrocytic profiles (Fig. 2c).

#### Depth-standardized detection and diagnostic contrasts

For nucleus $k$ with $L$ unique molecular identifiers (UMIs), including $s$ assigned to *SPP1*, I calculated $h_{\mathrm{k}} = \Pr(\mathrm{X} \geq 2)$ for X hypergeometric with population size $L$, $s$ successes and draw size 500. This integrates over all draws without replacement. The *SPP1*-high percentage was 100 times the mean of $h_{\mathrm{k}}$ over eligible nuclei in each donor. It estimates relative detection at a common depth (Fig. 3b,c).

I fitted linear models to donor percentages within bank, with diagnosis and the five basic covariates. Extended adjustment added log mean genes detected per nucleus, log median depth, log coefficient of variation of depth and log number of genes detected in the donor’*s* aggregate counts. I included tissue pH, RNA integrity and batch terms when complete and retained the original yield and mean depth. I predicted each donor’*s* outcome under each diagnosis and averaged the predictions across the whole bank. I used diagnosis-stratified donor jackknife errors and residual $t$ degrees of freedom for bank-specific detection contrasts.

For the original *SPP1* analysis, Holm adjustment covered four outcomes per pooling method. These were detection of at least two molecules, detection of at least one, assignment to a previously derived HBCC control state with the *SPP1* weight set to zero and joint high detection and assignment. The HBCC state was distinct from cluster A. For Fig. 2b I drew 2 000 diagnosis-stratified donor bootstrap samples per bank. Bank-specific percentile intervals retained draws with both adjusted cluster A fractions strictly between 0 and 1 (1 999 in McLean, 1 997 in NSW and 2 000 each in HBCC and MSSM). I also fitted a beta-binomial model with a logit mean and common precision within bank.

#### Contributions of cluster frequency and within-cluster rates

Let a denote the indicator of cluster A. I fitted identical regressions to the donor means of a, $ah$ and $h$. For each diagnosis and bank, let $f$, $j$ and $H$ be their standardized means. The conditional rates were $\mathrm{A} = j/f$ and $\mathrm{B} = (H - j)/(1 - f)$ (Fig. 2a). I decomposed $H = fA + (1 - f)\mathrm{B}$ within each bank, where $\Delta$ denotes schizophrenia (1) minus controls (0).

$$\text{Composition} = \Delta \mathrm{f} \times [(A_1 - B_1) + (A_0 - B_0)] / 2$$

$$\text{Within clusters} = [(f_1 + f_0) / 2] \times \Delta \mathrm{A} + [1 - (f_1 + f_0) / 2] \times \Delta \mathrm{B}$$

The terms sum to $\Delta \mathrm{H}$. I averaged the terms and their difference equally across banks, multiplied by 100 and recomputed both terms after each stratified donor deletion for Satterthwaite $t$ intervals (Fig. 2d). This arithmetic partition does not estimate mediation.

#### Comparing *PTPN2*, *TYMP* and *SPP1*

For direct comparisons, I applied identical eligibility and detection rules to *PTPN2*, *TYMP* and *SPP1*. Continuous expression was $\log_2(1 + \text{counts per million})$, pooling counts and total UMIs over eligible nuclei per donor. For Fig. 3a I standardized each marker across diagnoses within bank and used the extended diagnosis model. For each of two exploratory composites (expression or high fractions), I averaged the three within-bank standardized markers with equal weights, rescaled the mean to unit standard deviation and repeated standardization at each stratified donor deletion. I pooled effects as for the fraction analysis and used Holm adjustment across the two composites.

I computed the eight possible detection patterns from a shared draw without replacement using multivariate hypergeometric probabilities and inclusion–exclusion. I averaged nuclei within donor, then donors equally within bank and diagnosis. Let a and $b$ denote donor marginal probabilities and $j$ their joint probability. I decomposed excess joint detection, $\text{mean}(j) - \text{mean}(\text{a})\text{mean}(b)$, into the between-donor covariance (divisor equal to donor count) and $\text{mean}(j - ab)$ within donors. I averaged components equally across banks without covariate adjustment. Supplementary Table 7 examines sensitivity to finite nuclear sampling and detection criteria.

#### Marker enrichment using complementary gene sets

For marker enrichment I repeated clustering with the complementary gene set. I applied the same training-bank labeling rule to both partitions. The positive clusters were enriched for *PTPN2* and *SPP1*, respectively. I evaluated each gene using only the opposite half’s labels. Requiring ten eligible nuclei per cluster yielded 178 and 153 donors, respectively, with 190 distinct donors across both partitions (Fig. 3d).

For each gene, I calculated the probability of detecting at least one molecule in 500 UMIs. Within each donor I transformed each cluster mean as twice the arcsine of its square root and subtracted B from A. I averaged differences over donors and then banks, with equal weights at each step. I ranked 16 622 genes after excluding *SPP1* and restricting to detectable genes. For the 12 human microglial marker sets [17], I compared mean percentile ranks against 9 999 permutations within gene halves and detection-frequency twentieths. Benjamini–Hochberg adjustment included these 12 sets, 24 human Alzheimer’*s* disease sets and four mouse sets for each outcome and exclusion rule.

#### Predicting *SPP1*-high fractions from other genes

For prediction, I refitted the classifier outside MSSM using the half lacking *SPP1*. I oriented its centroid margin by the average adjusted training diagnosis contrast and fixed the pooled training-control normalization for transfer. For distances to A and B and intercentroid distance $D$, the margin was $(d_\text{B}^2 - d_\text{A}^2)/(2\text{D}^2)$. In 130 controls I calibrated the margin to high-count probability by fractional logistic regression with equal donor weights. I clipped margins to ±1, rounded to 0.01 and linearly interpolated log odds at knots spaced by 0.5, adding 0.005 times the sum of squared successive differences as a penalty. I averaged calibrated predictions per PsychAD donor and calculated within-diagnosis Spearman correlations with measured fractions (Fig. 3e). Normalization and outcomes use the same libraries.

#### Transfer to additional human cohorts

For the additional PsychAD comparison, I required concordant schizophrenia or control labels and Mount Sinai microglial annotations. Of 239 screened donors, 213 had sufficient nuclei. I removed 68 potential matches to earlier Mount Sinai profiles based on sex, age within one year and postmortem interval within one hour, treating missing information as compatible with a match. The 145 retained donors contributed 24 098 eligible nuclei. Demographic matching cannot establish independence.

For the *SPP1*-high contrast in Fig. 3c I fitted the extended linear model, including age, sex, postmortem interval and the six log-transformed sampling and detection measures. I used a diagnosis-stratified donor jackknife with a $t$ reference on 134 residual degrees of freedom. The high-fraction analysis accompanying the state comparison in Supplementary Data 3, sheet D3.5, used the alternative covariates described below.

I applied the fixed normalization and centroids fitted outside MSSM and classified positive margins as membership in cluster A (Supplementary Fig. 8). The strict comparison excluded possible overlaps and required concordant annotations (48 schizophrenia, 97 control donors). The expanded comparison retained 53 donors with schizophrenia and the same 97 controls. The model included age, its square, an indicator of top-coded age, sex, postmortem interval, log nuclear yield, log depth, log gene detection and log coefficient of variation of depth. I used percentile intervals from 3 000 diagnosis-stratified donor bootstrap draws.

#### Selection of additional astrocytic profiles

I linked the Mount Sinai PsychAD myeloid and prefrontal atlases by donor [19, 20]. The schizophrenia and control samples used the screened comparison in Fig. 3. For Alzheimer’*s* disease, I excluded possible matches to earlier Mount Sinai donors (same sex, age within one year after capping at 89 and postmortem interval within one hour), then sampled 100 donors from 208 eligible cases by shuffling sorted identifiers (Python seed 274). In a separate synthesis, PsychAD replaced the original Mount Sinai estimates.

To limit data transfer, I partitioned the PsychAD atlas into consecutive blocks of 1 251 rows. For each donor, I selected the block containing the most annotated astrocytes from that donor and read its first 1 250 rows, omitting the last row at the sparse index boundary. I retained the donor’*s* astrocytes, summed duplicate gene symbols and required at least 20 nuclei. This yielded 44 schizophrenia, 95 control and 99 Alzheimer donors. I checked sampling sensitivity using the next most informative disjoint block and examined astrocyte subtype composition. Sampling can favor particular preparations. Projections used the shared gene panel. Benjamini–Hochberg adjustment covered the two microglial measures across three groups and three pairwise contrasts.

I also analyzed older donors from the Seattle Alzheimer’*s* Disease Brain Cell Atlas dorsolateral prefrontal release [21, 22], excluding the younger reference series. The Micro-PVM annotation includes perivascular macrophages. Models additionally adjusted for neuropathological change category. The smaller prefrontal series GSE174367 [23] used annotated microglia and astrocytes, with diagnosis included as a covariate. This series used Fisher normal intervals and the partial-correlation $t$ test owing to limited sample size. Quality adjustments followed available detection and tissue measures in each cohort.

#### Projection of neuronal and astrocytic synaptic programs

I projected the neuronal (SNAP-*n*) and astrocytic (SNAP-a) components of the synaptic neuron and astrocyte program [4]. For each donor and cell class with at least 20 nuclei, I summed counts by gene and calculated $\log_2(1 + \text{counts per million})$ using total library counts before restriction to shared genes. I multiplied these values by the published signed discovery weights and summed over matched genes, dividing by the sum of their absolute weights. Across the four banks, 13 318 neuronal and 13 037 astrocytic genes retained 72.8% and 73.9% of the respective absolute weights. I kept the published weights fixed.

I pooled astrocytes. For SNAP-*n*, I standardized projections within bank and neuronal class and averaged the available scores equally, requiring at least four of six classes (layer 2/3, 5 and 6 intratelencephalic neurons, somatostatin interneurons, non-chandelier parvalbumin interneurons and vasoactive intestinal peptide interneurons). Of 269 donors with a microglial *SPP1* estimate, 267 had SNAP-a, 262 had SNAP-*n* and 261 had both.

#### Partial correlations across donors

Within each bank and diagnosis, I correlated ordinary least-squares residuals for each pair of measurements. Both regressions included age, sex, postmortem interval and the log number of nuclei and log mean library size in each population. For the neuronal composite, sampling covariates were averaged over contributing classes on the log scale. Quality-adjusted models added gene detection (log mean microglial genes per nucleus and log number of detected shared genes in the target pseudobulk), tissue pH where available and RNA integrity in New South Wales. A further model included mean standardized astrocytic expression of the available Hallmark hypoxia genes [18]. Models used complete cases. To estimate mean differences in projected SNAP, I fitted diagnosis as a predictor with the same basic covariates, dividing the outcome by its unadjusted within-bank standard deviation.

I also analyzed donor means of continuous margins from the held-out classifier. I transformed Pearson correlations using Fisher’*s z*, refitted both regressions after deleting each donor in turn and used jackknife standard errors. For diagnostic contrasts, I subtracted control from schizophrenia estimates within each bank and added the sampling variances. For paired comparisons of SNAP-a and SNAP-*n*, I used the same donors and covariates from all three populations and recomputed the difference at each deletion. Estimates were pooled using Paule–Mandel random effects with modified Hartung–Knapp intervals (scale bounded below by one). I back-transformed pooled correlations and their limits. The Benjamini–Hochberg family included two projections, two microglial measures (high fraction and mean continuous score) and three tests (each group and their difference), giving 12 tests (Fig. 4b–e and Supplementary Fig. 9a).

For *SPP1*-high, I included pH and RNA integrity when available for more than 80% of a bank, then restricted analyses to complete cases. For cluster A, I included these terms only when complete in the matched sample, retaining 113 donors with schizophrenia after quality adjustment versus 112 for *SPP1*-high. I averaged the cluster A correlations equally across banks on the Fisher scale and used donor jackknife errors with Satterthwaite *t* intervals. PsychAD intervals used donor jackknife errors and a *t* reference (Fig. 4a and Supplementary Fig. 7e).

#### Sensitivity to gene selection and marker measurement

In a post hoc sensitivity analysis, I excluded *PTPN2*, *TYMP* and *SPP1* from all cell-class feature sets before learning the five coordinates in the training banks. Total UMI denominators were unchanged. I re-estimated the sampling matrices using 16 nuclear groups and refitted the microglial direction in each set of three training banks using the regularized model and an uncorrected comparator. The direction was oriented by the training diagnosis contrast. I applied the resulting weights to the omitted bank and, for the fit omitting MSSM, to PsychAD. I retained the original SNAP-a projection and used the same within-diagnosis covariates, donor jackknife and pooling procedure. These pointwise intervals condition on the fitted directions, overlapping training sets and prior choice of cell class and markers. These analyses were outside the original multiple-testing family.

I computed partial correlations with each marker separately and conditioning on both others within diagnosis (Supplementary Fig. 9b). I repeated the comparison using continuous expression, including in PsychAD. For paired contrasts I differenced Fisher transformations within each bank and repeated both fits at every matched donor deletion to retain their covariance. Diagnosis contrasts compared independent groups within bank. I pooled estimates with the same random-effects procedure and back-transformed individual correlations. Holm adjustment covered three markers or three paired contrasts separately within each sample, measure and adjustment model.

For paired astrocytic analyses I estimated each donor’*s* sampling covariance across the three microglial measures by deleting one nucleus at a time. I subtracted the sum of these matrices weighted by the diagonal of the residual projection from the residual marker cross-product matrix. Reliability was the corrected to observed variance ratio. I recalculated partial correlations where estimable, leaving the astrocytic variance and cross-products unchanged. This sensitivity check assumes independent sampling errors across cell classes. I averaged correlations on the Fisher scale with equal bank weights.

#### Adjustment for astrocytic hypoxia

I compared models with and without the astrocytic hypoxia score in the same donors. I repeated the analysis after omitting each donor to assess influence (Supplementary Fig. 3c). I residualized the microglial fraction ($\mathrm{X}$), SNAP-a projection ($\mathrm{A}$) and hypoxia score ($H$) on all quality-adjusted covariates. The numerator of the partial correlation after adding $H$ is $r(\mathrm{X},\mathrm{A}) - r(\mathrm{X},H)r(\mathrm{A},H)$, and the denominator is the square root of $[1 - r(\mathrm{X},H)^2][1 - r(\mathrm{A},H)^2]$. I applied this identity separately in each sample before pooling. To assess reweighting, I also pooled the adjusted Fisher correlations using weights from the model without $H$. I measured collinearity as $1/(1 - \mathrm{R}^2)$ from regressing $H$ on all covariates in the quality model (Supplementary Figs. 3 and 9c), examined quadratic postmortem interval adjustment and repeated the analysis omitting pH and RNA integrity. In the four original banks, I additionally excluded *SPP1*, the 700 bank-specific classifier genes and available Hallmark hypoxia genes from SNAP-a, renormalizing the remaining absolute weights to sum to one.

#### Control-derived axis of glial covariation

In each split (Supplementary Fig. 7), I applied one 700-gene classifier to controls in the three training banks and to all donors in the omitted bank. The two inputs were the binary state fraction and sign-reversed SNAP-a. Within each training bank I adjusted control profiles for age, sex, postmortem interval, log yields and log depths for both populations. I estimated one residual covariance matrix per bank using the regularized model with a common penalty strength of five and a target mixing 90% positive-semidefinite corrected covariance and 10% isotropic covariance in standardized units.

For the state fraction I used $f(1 - f)/(n - 1)$, where $f$ is the observed fraction and $n$ the number of eligible nuclei. For the SNAP-a projection, I used a multinomial delta approximation with gradient $10^6 w_j / [\ln(2)(1 + 10^6 p_j)]$ for transcript proportion $p_j$ and weight $w_j$. This ignores heterogeneity across astrocyte nuclei. I assumed independent sampling errors across populations. I divided each variable by the square root of the mean unadjusted within-bank variance among training controls, using the same scale across banks. The leading eigenvector u of the average scaled residual covariance was oriented toward an increasing microglial fraction. The orthogonal vector $(u_2, -u_1)$ points toward a relative excess of the microglial measure.

I projected the omitted bank’*s* adjusted group contrast onto both directions. Proportions of explained variance refer only to the two residualized variables in each omitted group. In a stratified delete-one-donor jackknife I refitted training covariance, scale and rotation wherever a control was omitted, then recomputed the pooled contrasts. State assignments remained fixed. I used Satterthwaite $t$ intervals and Holm adjustment for the two directions. I used the larger of two one-sided $P$ values to test whether the parallel shift exceeded the absolute perpendicular shift.

For other cohorts I fixed the orientation learned outside MSSM. For the quality and hypoxia models in Supplementary Fig. 7c I kept the reference fixed. A separate analysis refitted the orientation after covariate adjustment. PsychAD comparisons used a shared three-group model. SEA-AD contrasted high with low or absent Alzheimer neuropathologic change, excluding the intermediate group. The series from Morabito and colleagues excluded one donor with missing postmortem interval. I estimated uncertainty by deleting training controls and target donors in turn. I kept overlapping samples separate.

#### Joint and subgroup analyses

In three-variable analyses of cluster A, *SPP1*-high and a partner score, I estimated within-donor covariance between the two microglial fractions as $(j - \mathrm{fH})/(n - 1)$, using the observed donor means defined for Fig. 2d. I divided the sample variance of nuclear $h$ by $n$ and assigned zero sampling variance to the partner. The descriptive models and partial-correlation tests were separate. Benjamini–Hochberg adjustment covered 30 follow-up correlations each in the four banks and PsychAD.

Additional analyses projected SNAP weights onto neuronal or astrocyte subpopulations. Thresholds were 10 or 20 nuclei, with at least 13 donors per diagnosis for the four-bank bivariate analyses. Comparisons of microglial marker sets split nuclei by detection of at least two panel genes after removing *SPP1*, or by the binary state assignment. At least five nuclei per side were required. Paired Fisher differences used donor deletion and a normal approximation across banks with adjustment over 12 comparisons. These overlapping panels do not uniquely identify subtypes.

#### Glial expression across the lifespan

I analyzed the public Aging_Cohort release [24], using the original Micro and Astro annotations. Of 291 donor records, 254 were annotated as normal controls and 232 had at least 20 nuclei per population, including at least 20 microglial nuclei with ≥500 UMIs. I summed all 56 668 microglial and 121 493 astrocytic nuclei by donor and population. I applied the original definition of the *SPP1*-high fraction and the signed SNAP-a weights. I standardized the four microglial projections from the three-marker exclusion analysis (Supplementary Fig. 4c) across donors and averaged them. I checked identifiers against HBCC and MSSM. All 76 matches were adult HBCC controls. Other overlap cannot be excluded.

I fitted natural cubic splines with knots at 0, 12, 25, 55 and 97 years, adjusting for sex, source and log nuclear yield and log mean depth for both populations. Postmortem intervals were not comparable. HBCC contributed 131 donors, including all 50 younger than 20 years. Mount Sinai contributed 101, including 61 of 70 donors aged 60 years or older. I used heteroscedasticity-consistent HC3 errors for mean curves. For each microglial measure paired with SNAP-a, I fitted a bivariate Gaussian working model to leverage-adjusted residuals, allowing separate spline and source effects on each log standard deviation and on the Fisher-transformed correlation. I refitted the model after deleting each donor to estimate uncertainty. Omnibus tests compared each spline with a constant. I applied Holm correction across three mean curves and two correlation curves.

I selected the adolescent window after inspecting the pilot analysis of donors aged 12 to 25 years (Supplementary Fig. 5). The pilot used up to 1 000 consecutive nuclei per donor, maximizing the smaller glial count up to 50 and resolving ties by proximity to the middle of the donor’*s* rows. I repeated the analysis on all nuclei and on unused nuclei from the same donors with the same coverage rules. Within each extraction, projections were standardized across eligible donors aged 12 to 25 before averaging. In those aged 12 to 19, partial correlations adjusted for linear age, sex and sampling measures. I estimated pointwise intervals by donor deletion on the Fisher scale. Six tests covered the averaged score, the score learned outside HBCC and the *SPP1*-high fraction, each with and without adjustment for 178 astrocytic hypoxia genes.

#### Adult deviations from control predictions

In each bank I predicted the microglial fraction from age, sex, postmortem interval, log yield and log depth in controls (154 total). I scored donors between the second-lowest and second-highest control ages, inclusive. Each control was omitted from its own fit. For cases I averaged predictions from the same fits. I compared observed minus predicted values by diagnosis. I refitted each model after donor deletion, holding eligibility limits fixed. I used equal weighting with Welch–Satterthwaite intervals or random effects. Sensitivities added hypoxia or sampling measures from both populations, or restricted cases to the marginal control ranges for postmortem interval and the four sampling measures.

I compared means and age slopes for five deviations. I used percentage points for the fraction, training-control standard deviations for each expression score and half the sum and half the difference of the two standardized deviations. Holm correction covered ten tests per pooling method.

#### Spatial RNA expression and local covariation

I analyzed 279 806 Visium spots from Brodmann area 46 (GSE307403) [25], one section from each of 32 schizophrenia and 31 control donors. I retained the published expression-defined domains. To estimate RNA composition, I fitted unsmoothed Poisson mixtures of control HBCC reference profiles, with spot depth as an offset, non-negative weights and gamma penalties. The reference included 11 background components and two microglial profiles separated by the sign of the Mount Sinai-excluded score (paired profiles from 19 controls). Of 607 features, 225 distinguished the two microglial components. The initial spatial proxy was the high-state share of fitted microglial RNA. Measured tissue *SPP1* was a secondary endpoint.

Within sections, I regressed ln(1 + counts per 10 000) on domain and linear and quadratic terms for log depth, DAPI, NeuN and claudin-5 staining and estimated RNA contributions (ln[1 + 1 000 × weight]) from microglia, perivascular macrophages, astrocytes, oligodendrocytes, their precursors, neurons and vascular cells. I compared adjusted domain means with the equally weighted mean across the five cortical domains, scaling by the section-wide spot standard deviation. Each included domain required ten spots. Limited covariate overlap can necessitate extrapolation.

For local associations I standardized residuals for both transcripts within section. For the distance profile I summarized neighboring spots in rings centered on one to five lattice pitches (Fig. 5c). For each focal spot with both neighborhoods represented in its domain, I multiplied residual *SPP1* by the difference between mean *CD44* residuals at 0.8–1.2 and 2.94–5.06 lattice pitches (Fig. 5d). One pitch was the median nearest-neighbor separation, approximately 100 µm. I averaged these products within donors and tested their mean using a one-sample *t* test. Diagnostic contrasts adjusted for age, sex, postmortem interval and RNA integrity with HC3 robust standard errors. Benjamini–Hochberg adjustment covered 42 tests (mean and diagnostic contrast for ten tissue and eleven proxy comparisons). Section maps (Fig. 5a) show the donor per group closest to pooled medians by Euclidean distance across standardized coverage, depth, white matter plus transition fraction and DAPI.

I analyzed domain localization separately from the ligand–receptor comparisons. The domain contrasts used a seven-test family. The white matter versus cortex comparison was part of a separate family of nine anatomical tests (Fig. 5b).

#### Perivascular macrophage sensitivity

In the single-nucleus cohorts, I applied thresholds of one or two detected marker genes at native depth to the panels in Supplementary Table 12. I retained the original classifications, astrocytic scores and sampling covariates, then required at least 20 retained microglial nuclei with 500 or more UMIs. I compared the original and filtered estimates in the same eligible donors (Fig. 5e). The eight-gene filter was also available in SEA-AD, but could not be applied to the stored PsychAD profiles.

#### Microglial composition across diagnoses

For within-bank comparisons, I expanded PsychAD to 740 donors with reported age, positive postmortem interval and at least 20 eligible nuclei. I used Tier 1 diagnoses, requiring concordant normal labels for controls. This analysis allowed potential overlap with earlier samples. The three groups in Fig. 6a–d comprised 146 controls, 75 donors with schizophrenia and 300 with Alzheimer’*s* disease. For each subtype, I summed nuclear *SPP1*-high probabilities within that subtype and divided by all eligible microglial nuclei in the donor. I also measured subtype abundance separately.

Pairwise linear regressions included age, squared age, an indicator for ages recorded as 89+, sex, postmortem interval and log-transformed nuclear count, mean depth, mean detected genes and depth coefficient of variation. I used HC3 standard errors and residual $t$ inference. I applied Benjamini–Hochberg adjustment to 17 subtype outcomes across three contrasts (51 tests). I repeated the Alzheimer’*s* disease versus schizophrenia contrast after restricting to concordant diagnoses without flagged overlap (235 donors) or adding Braak and CERAD scores (371 donors). I also matched donors without replacement on sex and age-capping status within three years of age. Linear assignment minimized absolute differences in age, postmortem hours divided by ten and log depth, summed across pairs. The matched analysis compared within-pair differences across 60 pairs. I also computed the expected high fraction within the annotated subtype, restricting the denominator to nuclei of that subtype and omitting donors with no such nuclei.

For HuMicA homeostatic and lipid-associated markers [27], I used all annotated microglial counts from eligible donors. I averaged standardized $\log_2(1 + \text{counts per million})$ across mapped positive markers in the common gene set excluding *SPP1*, then standardized each score across 740 donors. Correction covered 29 program scores or score differences across 13 group comparisons (377 tests).

#### Transfer of the *GPNMB*-associated subtype annotation

I fitted ridge logistic regression to the PsychAD ADAM_GPNMB label (C = 0.02), weighting nuclei inversely by donor yield with mean weight one. A shared filter excluded *SPP1* and genes with fewer than five pooled counts in more than 90% of extracted donors. Within each training set, I ranked genes by absolute weighted covariance of log-normalized expression (per 10 000) with the binary label, divided by the weighted expression standard deviation floored at 0.1. I used the top 150 features, with five donor-grouped folds for PsychAD and the full fit for transfer to the four banks and SEA-AD. In PsychAD I predicted each donor using a model fitted in the other four folds.

For each donor, I averaged the products of predicted subtype and *SPP1*-high probabilities and assigned the balance to the remaining component. The remaining component includes fractional weights from all nuclei and does not define a *GPNMB*-negative population (Fig. 6e,f). I compared their correlations with projected SNAP-a by paired donor deletion on the Fisher scale, holding classifier weights fixed. Adjustment covered 36 contrasts across six samples, three covariate sets and two specifications (parallel regressions or additional conditioning on the other component).

#### Joint analysis of cluster and subtype assignments

I linked the classifications in Figs. 2 and 6 by bank, donor and archived row order within donor. Depth, *SPP1* count and perivascular marker score agreed for all 65 939 source rows in the retained donors. This check establishes consistency of row order without a unique barcode match. The depth threshold retained 65 837 nuclei. In PsychAD and SEA-AD, I used the 700-gene model trained outside MSSM with fixed normalization. The subtype probabilities came from the donor-held-out fits in PsychAD and the full PsychAD fit in SEA-AD. I held both classifiers fixed during inference.

For each nucleus, let a and $b = 1 - \mathrm{a}$ indicate clusters A and B, $p$ denote the estimated probability of the *GPNMB*-associated subtype, $\mathrm{R} = 1 - p$ denote its remaining weight and $h$ denote the *SPP1*-high probability. The four products partition the signal exactly.

$$h = aRh + bRh + aph + bph$$

I averaged each term over all eligible microglial nuclei per donor and multiplied by 100. I used the extended diagnostic models, equal bank weights and 19 999 wild bootstrap draws with Holm correction over the four contrasts (Fig. 6g). Supplementary Fig. 10a uses donor deletion for the alternative estimates, including random effects, exclusion of nuclei expressing at least two of eight perivascular markers, and PsychAD with predicted probabilities or observed subtype labels. In PsychAD I used the concordant sample and the regression covariates of Supplementary Fig. 8.

For cluster A’*s* share of the remaining *SPP1*-high signal I divided the adjusted group mean of $aRh$ by that of $Rh$. I compared this with the ratio for $aR$ and R. I calculated each ratio within bank before averaging across banks and repeated the calculations at every donor deletion (Supplementary Fig. 10b).

#### Contributions and within-cluster rates

I compared the correlations of the donor means of $aRh$ and $bRh$ with SNAP-a using paired differences on the Fisher scale. I pooled each correlation and the paired difference separately by random effects across the four banks. The six samples were schizophrenia and controls in the four banks, schizophrenia, controls and Alzheimer’*s* disease in PsychAD, and the pooled SEA-AD sample. Benjamini–Hochberg adjustment covered six samples and three covariate models (18 tests, Fig. 6h and Supplementary Fig. 10c).

Within-cluster rates were $\Sigma(aRh)/\Sigma(aR)$ and $\Sigma(bRh)/\Sigma(bR)$. I compared contributions and rates in donors with positive denominators, required at least five weighted nuclei per cluster in a sensitivity analysis and separately adjusted contributions for the cluster A fraction in the full sample. The four rows of Supplementary Fig. 10d used separate families of 17, 17, 13 and 18 paired comparisons.

#### Additional prediction analyses

To evaluate transfer of within-bank differences in SNAP-a, I fitted linear models in three banks at a time within diagnosis, weighting banks equally in the mean squared loss. I standardized predictors within each bank, including the omitted bank, and used a common training intercept. The marker-only analysis omitted covariates. I scored predictions by one minus the ratio of prediction error variance to outcome variance within the omitted bank, averaged equally across folds. This metric ignores shifts in the mean and can be negative. I refitted models in 4 999 paired donor bootstrap samples stratified by bank and diagnosis for percentile intervals, holding marker and target selection fixed. Supplementary Table 8 includes covariate and scaling sensitivities.

#### Exploratory screen for differences in correlation

For the methodological examples in Supplementary Fig. 2, a separate unpenalized bivariate model compared a common latent correlation with diagnosis-specific correlations while allowing separate variances and covariate slopes. Scores averaged standardized log expression of at least five genes detected in at least half of eligible donors per class. The screen covered 7 282 gene sets (Gene Ontology biological processes, Reactome [29], Hallmark and seven investigator-defined sets). Minimum yields varied by class (2, 5 or 20 nuclei). Bank-specific standardization included other available diagnoses. Within each group and bank I required both cell classes and adjusted for age, sex, postmortem interval, yields and depths. I used diagonal grouped nuclear jackknife errors and required at least five residual degrees of freedom per group. I combined signed square roots of likelihood ratios using unit-normalized weights proportional to the inverse square root of the sum across groups of 1/(residual degrees of freedom − 2). Two-sided normal approximations underwent Benjamini–Hochberg adjustment per method over 2 404 129 multi-bank comparisons, counting failures as $P = 1$. These comprised 1 659 329 same-pathway comparisons and 744 800 comparisons between different Hallmark sets [18]. Comparators used zero sampling variance, Fisher transformations or moment subtraction. I repeated the Hallmark analysis with quality adjustment and then with an astrocytic hypoxia covariate, correcting within the smaller family. Examples were selected after screening.

#### Pooling and uncertainty

For $k$ contributing banks with estimates $\theta_\mathrm{b}$ and sampling variances $s_\mathrm{b}^2$, I used random-effects weights $w_\mathrm{b} = 1/(s_\mathrm{b}^2 + \tau^2)$. If the weighted residual sum of squares $Q$ at $\tau^2 = 0$ exceeded $k - 1$, I estimated $\tau^2$ by solving $Q = k - 1$ (Paule–Mandel). Otherwise I set $\tau^2$ to zero. For the weighted mean I used variance $\max[1, Q/(k - 1)]/\Sigma_\mathrm{b} w_\mathrm{b}$ and a $t$ reference with $k - 1$ degrees of freedom [16]. Thus a four-bank analysis has three degrees of freedom, even when many donors contribute.

Equal weighting targets these specific banks. For the principal equal-bank percentage contrasts I applied independent random signs to HC3-adjusted residuals from unrestricted fits at donor level, added the fitted values, refitted the models and studentized the average contrast with HC3 errors (19 999 draws). For jackknife inference I summed independent bank variance contributions after squaring the pooling weights and used Satterthwaite degrees of freedom where indicated.

#### Statistical reporting

Unless specified otherwise, tests of group differences and correlations were two-sided. The age models used omnibus F tests. Confidence intervals are pointwise 95% intervals. $P$ denotes an unadjusted value unless specified. Lowercase $q$ denotes Benjamini–Hochberg adjustment [28] within the indicated family. No correction covers the full sequence of exploratory decisions. Estimates generally condition on fitted scores, sampling variances and annotations. Supplementary Tables 1–8 and the accompanying code provide aggregate contrasts and sensitivity analyses.

I used Python with NumPy, SciPy, pandas and scikit-learn. Figure panels report estimates rounded after the contrasts were computed. Pointwise intervals do not account for decisions to select a cell class, markers, partitions or follow-up cohorts.

#### Source datasets

The discovery collections comprise dorsolateral prefrontal cortex from the Human Brain Collection Core (HBCC), prefrontal cortex from McLean and Mount Sinai (MSSM), and orbitofrontal cortex (Brodmann area 11) from the New South Wales Brain Tissue Resource Centre (NSW). The HBCC matrix is available from CZ CELLxGENE Discover [10]. McLean and MSSM matrices are distributed as SZBDMulti-Seq and CMC, respectively, by brainSCOPE (https://brainscope.gersteinlab.org/output-sample-annotated-matrix.html) [11, 12]. The NSW count matrix is available from Gene Expression Omnibus (GEO) under GSE254569 [13].

The additional Mount Sinai analyses use the PsychAD atlas and companion myeloid release [19, 20]. The Seattle Alzheimer’s Disease Brain Cell Atlas (SEA-AD) analyses use the dorsolateral prefrontal release [21, 22]. For CELLxGENE files, append the identifiers below and the extension .h5ad to https://datasets.cellxgene.cziscience.com/. HBCC uses 48236cb7-cf11-4462-bd80-f687532dcaba. PsychAD uses bd4f1702-c5c0-4f76-9717-7ffdea263043 for astrocytes and 44e42474-0297-463b-92b0-4b47decf699e for myeloid cells. SEA-AD uses a3092416-4409-4805-aacb-be6fab3d9fb4 for Micro-PVM and c4675fdb-f3d1-45f7-85b2-ab7e70f5e4a1 for astrocytes. The lifespan analysis used Aging_Cohort [24] with identifier 8f8072c6-8ec1-41fa-bd05-827e84b57b63.

GEO series GSE174367 provides the additional prefrontal Alzheimer’s disease series [23]. Spatial expression and coordinates were taken from the Samui release linked to the Lieber Institute project (https://research.libd.org/spatialDLPFC_SCZ/, GEO GSE307403) [25]. SNAP discovery weights and microglial marker sets derive from published resources [4, 17, 27]. The original repositories govern access to individual-level data. No new sequencing data were generated.

### Supplementary Table 9. Study design and reuse of donors

The rows follow the sequence of analyses. The original primary comparison used random effects for the *SPP1*-high fraction. Analyses following marker selection were exploratory. For each held-out bank, I trained the model in the other three banks.

| Analysis | Sample and question | Interpretation and sample overlap |
| --- | --- | --- |
| **Cell-class screen**<br>Fig. 1a–e | 335 donors, 19 cell classes. I ranked classes by the ratio of sampling-corrected variances. | Microglia ranked first. No class passed the 19-test correction (microglia $q = 0.834$). The ranking guided follow-up. |
| **Marker selection**<br>Fig. 1f–h | 271 donors. I estimated the microglial axis and ranked genes in three banks at a time. | All four rankings informed the choice of three markers. Held-out correlations assess transfer after this selection. |
| ***SPP1* detection**<br>Fig. 3b,c | 269 donors. I estimated the probability of detecting ≥2 *SPP1* molecules in 500 UMIs. | The random-effects difference was 4.99 points [−2.42, 12.40]. The equal-weight mean for these four banks was 6.10 points [1.72, 10.49]. |
| **Cluster A**<br>Fig. 2a–d | The same 269 donors. I estimated cluster A frequency and separated changes in cluster proportions and detection rates. | I clustered control nuclei without *SPP1*. Each held-out bank contributed unlabeled nuclei for normalization. I assessed *SPP1* after classification. |
| **Glial association**<br>Fig. 4a–e | 267 donors had paired microglial and astrocytic profiles. I examined neuronal SNAP before SNAP-a. | Some donors may have contributed to the published program weights. The microglial classifier did not use the astrocytic projection. |
| **Glial axis**<br>Supplementary Fig. 7 | The same 267 donors contributed to estimation or projection according to fold and diagnosis. | Only controls contributed to the direction of covariation. Both the parallel and perpendicular projections could vary by diagnosis. |
| **PsychAD**<br>Figs. 3, 4 and 6, Supplementary Fig. 8 | 145 donors for transfer. Paired profiles in 44 Sz, 95 HC and 99 AD. Broader comparison in 75 Sz, 146 HC and 300 AD. | Screening reduced possible overlap with MSSM for transfer. The larger subtype analysis allowed overlap. The PsychAD analyses share donors. |
| **Other cohorts**<br>Figs. 4–6 and Supplementary Fig. 5 | SEA-AD, 80 donors. Morabito, 17. Lifespan, 232 controls. Spatial transcriptomics, 63 donors. | These studies address aging, pathology or anatomy. The lifespan sample includes 76 matched HBCC identifiers. |
| **Joint analysis**<br>Fig. 6g,h and Supplementary Fig. 10 | I split subtype-weighted and remaining *SPP1*-high signals between clusters A and B. | The four banks retained the assignments in Fig. 2a. I applied a fixed classifier to PsychAD and SEA-AD. Contributions and rates use different denominators. |

Sz, schizophrenia. HC, controls. AD, Alzheimer’s disease. Counts refer to donors and cannot be summed across rows. Brackets indicate pointwise 95% confidence intervals. Differences in fractions are in percentage points.

### Supplementary Table 10. Transfer and precision of cluster A estimates

#### a Effect of normalization on the adjusted cluster A difference

| Sample | Sz / HC | Local | Frozen | Local − frozen |
| --- | --- | --- | --- | --- |
| HBCC | 38 / 77 | 15.2 [2.7, 28.8] | 10.5 [0.3, 22.0] | 4.7 [0.1, 9.7] |
| McLean | 18 / 20 | 26.0 [7.8, 43.2] | 26.7 [8.9, 45.0] | −0.7 [−8.5, 4.8] |
| MSSM | 23 / 25 | 12.8 [−8.2, 31.6] | 15.6 [−8.0, 35.2] | −2.8 [−16.0, 11.2] |
| NSW | 35 / 33 | 3.6 [−13.1, 26.8] | 4.2 [−12.4, 27.1] | −0.6 [−3.6, 2.5] |
| Four banks | 114 / 155 | 14.4 [6.0, 23.5] | 14.2 [5.6, 23.8] | 0.2 [−4.0, 4.2] |
| PsychAD | 48 / 97 | 7.1 [−3.6, 17.7] | 8.9 [−4.6, 22.0] | −1.8 [−8.1, 4.7] |

Entries are adjusted schizophrenia (Sz) minus control (HC) differences in percentage points [95% CI] or paired changes in these differences. Local normalization uses unlabeled target nuclei. Frozen normalization uses pooled training controls. Both apply the same 700-gene model within each target. Training for PsychAD excluded MSSM.

I used all paired diagnosis-stratified donor bootstrap samples (2,000 per bank and 3,000 in PsychAD), averaging banks equally in each draw. Unlike Fig. 2b, this comparison retained draws with fractions outside the open unit interval. Fig. 2b uses a studentized wild bootstrap for the pooled estimate. All intervals condition on fitted normalization and assignments.

#### b Cluster A levels and precision in PsychAD

| Rule | Adj. HC | Adj. Sz | HC SD | Sz SD | Residual SD | Bootstrap SE |
| --- | --- | --- | --- | --- | --- | --- |
| Frozen | 45.54 | 54.43 | 39.92 | 39.92 | 35.67 | 6.65 |
| Local | 28.89 | 35.95 | 32.81 | 38.73 | 30.23 | 5.38 |

Both rules used the same 24,098 nuclei from 145 donors. Adjusted levels are percentages. SDs describe observed donor variation within groups. The residual SD follows adjustment. The bootstrap SE quantifies uncertainty in the group contrast. The variance inflation factor for diagnosis was 1.12. The two rules correlated at $r = 0.916$ across donors. Local minus frozen levels differed by −16.65 points in controls and −18.48 in schizophrenia.

An earlier analysis averaged eight assignments, including panels with *SPP1* and folds trained with MSSM. In these 145 donors, the original covariates and stratified donor jackknife gave a difference of 8.77 points [−3.55, 21.09]. This analysis shares donors with the current comparison.

#### c Random-effects estimates across comparable banks

| Outcome | Q | $P$ for Q | $I^2$ (%) | $\tau$ (pts) | Random effects [95% CI] | $P$ |
| --- | --- | --- | --- | --- | --- | --- |
| Cluster A, local | 2.46 | 0.482 | 0.0 | 0.00 | 14.87 [0.24, 29.50] | 0.048 |
| Cluster A, frozen | 3.00 | 0.392 | 0.0 | 0.00 | 13.01 [−0.49, 26.51] | 0.055 |
| *SPP1*-high | 3.60 | 0.308 | 16.7 | 1.91 | 4.99 [−2.42, 12.40] | 0.121 |

Cochran’s Q has three degrees of freedom. $I^2$ quantifies heterogeneity. $\tau$ estimates the between-bank standard deviation in percentage points. A zero estimate does not establish homogeneity. With local normalization, the modified Hartung–Knapp SE was 4.60 points, giving a 95% interval half-width of 14.63 points with three degrees of freedom. $P$ values are nominal. The code archive includes normalized bank weights.

### Supplementary Table 11. Hypoxia and clinical covariate availability

#### a Collinearity and residual associations in matched models

| Sample | X | $n$ | VIF | H $R^2$ (%) | X partial $R^2$ (%) | A partial $R^2$ (%) | $r$ after QC | $r$ after QC + H |
|---|---|---|---|---|---|---|---|---|
| HBCC | High | 37 | 2.53 | 60.4 | 23.6 | 42.7 | −0.55 | −0.35 |
| HBCC | State | 37 | 2.53 | 60.4 | 26.8 | 42.7 | −0.61 | −0.42 |
| McLean | High | 18 | 3.28 | 69.5 | 0.1 | 13.2 | −0.22 | −0.23 |
| McLean | State | 18 | 3.28 | 69.5 | 1.5 | 13.2 | −0.40 | −0.39 |
| MSSM | High | 22 | 12.06 | 91.7 | 44.5 | 76.3 | −0.55 | 0.09 |
| MSSM | State | 23 | 12.48 | 92.0 | 33.6 | 73.9 | −0.54 | −0.09 |
| NSW | High | 35 | 2.26 | 55.8 | 70.4 | 76.3 | −0.78 | −0.18 |
| NSW | State | 35 | 2.26 | 55.8 | 51.0 | 76.3 | −0.69 | −0.21 |
| PsychAD | High | 44 | 2.19 | 54.4 | 45.8 | 40.3 | −0.74 | −0.55 |
| PsychAD | State | 44 | 2.19 | 54.4 | 12.6 | 40.3 | −0.63 | −0.56 |
| SEA-AD | High | 80 | 1.90 | 47.5 | 28.2 | 27.6 | −0.61 | −0.46 |

X denotes the microglial measure. High, *SPP1*-high fraction. State, cluster A fraction. A, astrocytic synaptic program score (SNAP-a). H, astrocytic hypoxia score. All rows except SEA-AD use donors with schizophrenia. SEA-AD includes all eligible donors and adjusts for neuropathology. Each row uses identical donors before and after adding H to the quality-adjusted model (QC).

Regressing H on the QC covariates gives the first $R^2$ and the variance inflation factor, VIF = $1/(1 - R^2)$. The partial $R^2$ columns give squared correlations of H with X or A after residualizing each variable on the same design. They quantify shared residual variation.

For the original *SPP1*-high model, pH and RNA integrity entered if available in over 80% of the bank, followed by complete-case analysis. The cluster A model required these variables to be complete in the paired sample. MSSM therefore includes 22 donors with pH for *SPP1*-high and 23 without pH for cluster A. In-sample $R^2$ can be high with many covariates relative to sample size. The adjusted $R^2$ for the MSSM *SPP1*-high model was 84.2%.

#### b Linked fields in the schizophrenia and control samples

| Collection | Donors | Age | Sex | PMI | pH | RIN | Batch |
|---|---|---|---|---|---|---|---|
| HBCC | 115 | 115 | 115 | 115 | 115 | 0 | 0 |
| McLean | 38 | 38 | 38 | 38 | 0 | 0 | 0 |
| MSSM | 48 | 48 | 48 | 48 | 47 | 0 | 0 |
| NSW | 68 | 68 | 68 | 68 | 68 | 68 | 68 |
| PsychAD | 145 | 145 | 145 | 145 | 0 | 0 | 0 |

Counts indicate observed covariates in the harmonized donor records. PMI, postmortem interval. RIN, RNA integrity number. PsychAD refers to the concordant sample. Linked antipsychotic exposure, smoking, cause or manner of death, suicide and agonal physiology were unavailable for the original banks, the 139 paired PsychAD donors with schizophrenia or control diagnoses and the broader PsychAD comparison. This audit covers the inputs used here. Repositories may hold additional information separately.

### Supplementary Table 12. Excluding nuclei with perivascular markers

#### a Diagnostic differences in matched donors before and after filtering

| Panel, rule | $n$ | Nuclei | State before | State after equal banks | State after random effects | High after equal banks |
|---|---|---|---|---|---|---|
| Four, ≥1 | 252 | 36,628 | 15.41 | 15.02 [6.82, 23.20] | 15.87 [0.49, 31.26] | 5.80 [1.54, 10.12] |
| Six, ≥1 | 248 | 36,788 | 11.13 | 11.61 [3.65, 19.73] | 12.26 [−7.57, 32.09] | 5.96 [0.46, 11.45] |
| Eight, ≥2 | 256 | 49,763 | 14.69 | 14.85 [6.14, 23.28] | 15.07 [−0.61, 30.75] | 6.36 [1.88, 10.77] |
| Eight, ≥1 | 215 | 26,308 | 15.50 | 15.15 [5.41, 24.66] | 17.17 [−3.51, 37.85] | 5.25 [−0.46, 10.91] |

State, cluster A fraction. High, *SPP1*-high fraction. Effects are adjusted schizophrenia minus control differences in percentage points [95% CI]. Each row uses the same donors before and after filtering. State differences before filtering use equal bank weights. For *SPP1*-high, the corresponding differences before filtering were 6.21, 5.46, 6.38 and 5.54 points in row order. Equal-bank intervals use 19,999 wild bootstrap draws. Random-effects intervals use modified Hartung–Knapp inference with Paule–Mandel heterogeneity estimates.

#### b Partial correlations with SNAP-a in schizophrenia

| Panel, rule | $n$ | State before | State after [95% CI] | High before | High after [95% CI] |
|---|---|---|---|---|---|
| Four, ≥1 | 106 | −0.61 | −0.61 [−0.79, −0.34] | −0.70 | −0.67 [−0.87, −0.27] |
| Six, ≥1 | 105 | −0.61 | −0.62 [−0.80, −0.34] | −0.70 | −0.70 [−0.88, −0.31] |
| Eight, ≥2 | 106 | −0.61 | −0.62 [−0.80, −0.32] | −0.70 | −0.67 [−0.88, −0.27] |
| Eight, ≥1 | 91 | −0.58 | −0.55 [−0.88, 0.13] | −0.70 | −0.69 [−0.89, −0.25] |

Correlations use basic adjustment and Fisher-scale pooling with equal bank weights for cluster A and random effects for *SPP1*-high. The strict eight-marker analysis includes MSSM with four residual degrees of freedom. With a minimum of six residual degrees of freedom, three banks contributed ($n = 78$), yielding $r = -0.72$ for cluster A and −0.69 for *SPP1*-high. The archive includes alternative pooling and hypoxia models. These comparisons do not test equivalence.

#### c Marker definitions and eligibility

I excluded nuclei expressing at least the indicated number of panel genes at native depth. The four markers were *MRC1*, *CD163*, *F13A1* and *LYVE1*. The six-gene panel comprised *CD36*, *COLEC12*, *F13A1*, *FOLR2*, *LYVE1* and *MRC1*, all absent from the four cluster classifiers. The eight-gene panel added *MSR1* and *CD163* to these six. *MSR1* appeared in all four classifiers and *CD163* in two.

Nuclei required ≥500 UMIs and donors required ≥20 retained nuclei. I held assignments, astrocyte scores and original sampling covariates fixed. For the four-gene panel, 29,005 of 65,837 nuclei met the exclusion rule. Another 204 were lost to the donor threshold. Detection depends on depth and these filters can remove microglia and miss macrophages.

In SEA-AD, excluding nuclei expressing any of the eight markers retained 7,087 nuclei in 79 donors. The *SPP1*-high correlation changed from −0.56 to −0.54 [−0.69, −0.35] and was −0.42 [−0.61, −0.18] after quality and hypoxia adjustment. The stored PsychAD profiles did not support this eight-marker filter.

### Supplementary Figure 1. Exploratory comparison of transcriptional variation across 19 prefrontal cell classes

**Exploratory ranking of cell classes by between-donor variation**

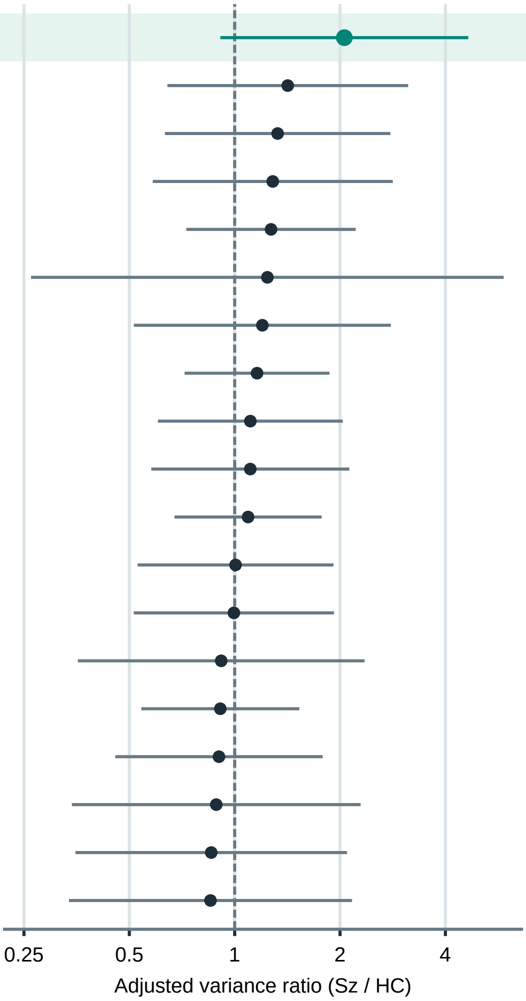



| Cell class | Banks | Ratio (95% CI) | BH q |
| --- | --- | --- | --- |
| **Microglia** | **4** | **2.06 (0.92–4.60)** | **0.834** |
| L6b | 3 | 1.42 (0.65–3.10) | 0.834 |
| L6 CT | 3 | 1.33 (0.64–2.76) | 0.834 |
| L5/6 NP | 3 | 1.28 (0.59–2.80) | 0.834 |
| L6 IT | 4 | 1.27 (0.74–2.19) | 0.834 |
| L6 IT Car3 | 3 | 1.24 (0.26–5.81) | 0.834 |
| LAMP5 LHX6 | 3 | 1.20 (0.52–2.77) | 0.834 |
| Astrocyte | 4 | 1.16 (0.73–1.85) | 0.834 |
| OPC | 4 | 1.11 (0.61–2.02) | 0.834 |
| L4 IT | 3 | 1.11 (0.58–2.10) | 0.834 |
| Oligodendrocyte | 4 | 1.09 (0.68–1.75) | 0.834 |
| SST | 4 | 1.01 (0.53–1.90) | 0.979 |
| ADARB2 | 3 | 0.99 (0.52–1.90) | 0.979 |
| L5 IT | 4 | 0.92 (0.36–2.33) | 0.874 |
| PVALB non-ChC | 4 | 0.91 (0.55–1.51) | 0.834 |
| L2/3 IT | 4 | 0.90 (0.46–1.77) | 0.834 |
| Chandelier | 4 | 0.89 (0.35–2.27) | 0.842 |
| LAMP5 | 4 | 0.86 (0.35–2.07) | 0.834 |
| VIP | 4 | 0.85 (0.34–2.14) | 0.834 |

The ratio compares summed residual variance across five transcriptional scores in schizophrenia (Sz) and controls (HC). For each bank, the scores were learned from controls in the other banks. Models adjusted for age, sex, postmortem interval, nuclear yield and sequencing depth, with subtraction of sampling covariance estimated by deleting individual nuclei. Donor deletion provided standard errors. Points and lines show Paule–Mandel random-effects estimates and modified Hartung–Knapp 95% confidence intervals (CI), pooled on the log scale and back-transformed. The dashed line denotes equal variance. The table reports the number of contributing banks and Benjamini–Hochberg (BH) adjustments of two-sided P values across cell classes. Cell classes are ranked by the estimated variance ratio. Microglia ranked first ($P = 0.065$, $q = 0.834$) and were selected for further analysis. No class passed $q < 0.05$. Repeating cell selection within three banks at a time gave microglial ranks of 2, 1, 4 and 1 when omitting HBCC, McLean, MSSM and NSW, respectively (basic adjustment, grouped jackknife). With extended adjustment the corresponding ranks were 1, 1, 18 and 1 (Supplementary Table 6). IT, intratelencephalic. CT, corticothalamic. NP, near-projecting. OPC, oligodendrocyte precursor cell. ChC, chandelier cell.

### Supplementary Figure 2. Donor-specific measurement error changes which cross-cell associations pass an exploratory screen

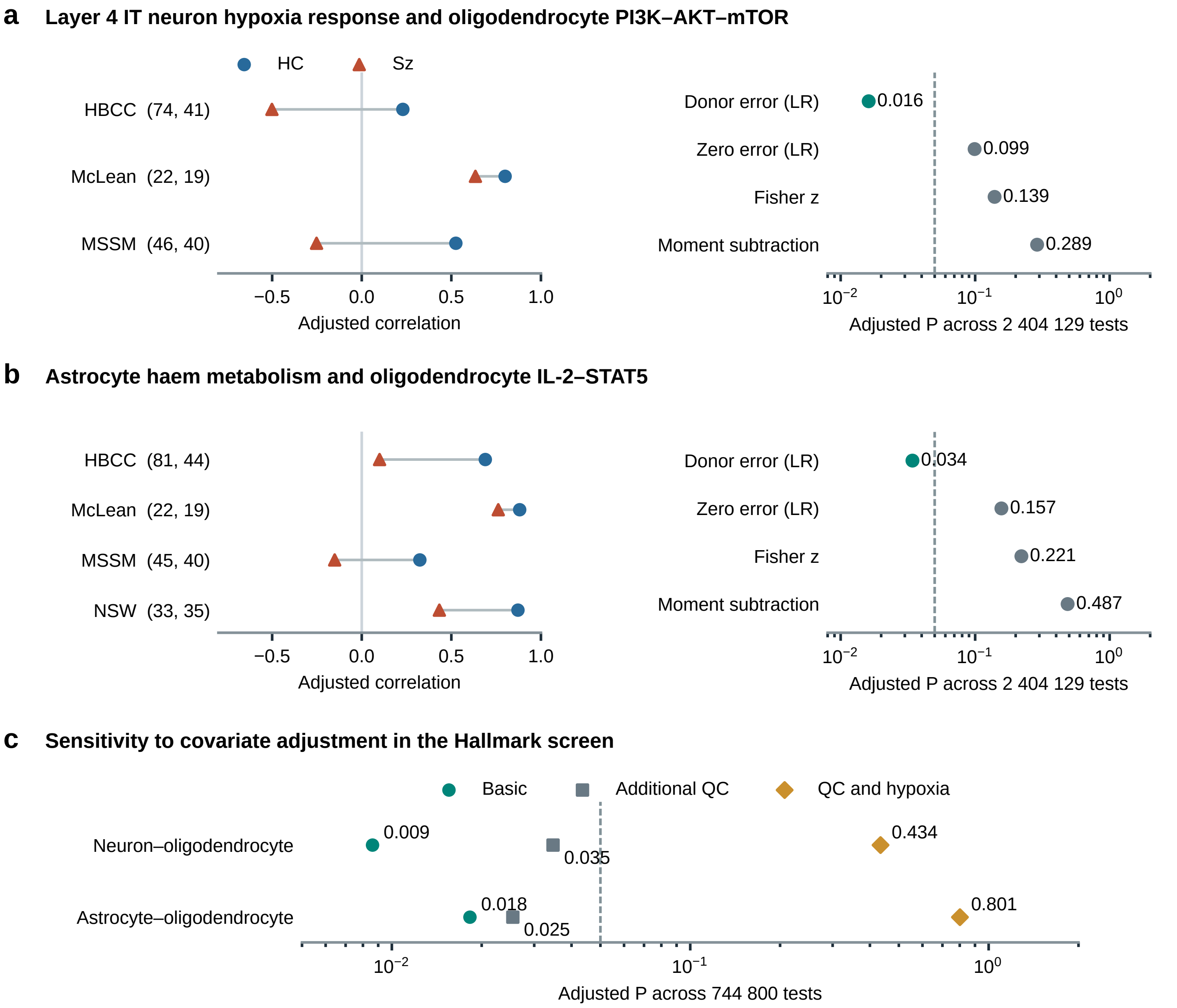



**a, b,** Two examples selected after screening. Left, estimated correlations between donor-level expression scores in controls (HC, circles) and schizophrenia (Sz, triangles). Parentheses give donor counts (HC, Sz). Lines join estimates from the same brain bank. IT, intratelencephalic. Right, two-sided tests of a diagnostic difference in correlation using a likelihood ratio (LR) with donor-specific sampling variance or zero sampling variance, Fisher transformation or moment subtraction. Signed statistics were pooled across banks and approximate normal P values adjusted by the Benjamini–Hochberg procedure. Dashed lines mark 0.05.

**c,** Adjustment for quality covariates (QC) and the astrocytic hypoxia score in the smaller Hallmark test family. Basic models account for age, sex, post-mortem interval, nuclear counts and sequencing depth. Neither association passes the threshold after hypoxia adjustment. These examples illustrate sensitivity to modeling choices. They do not establish greater power or validate the regularized estimator. The LR tests use unpenalized bivariate models.

### Supplementary Figure 3. Two brain banks show the largest attenuation after adjustment for astrocytic hypoxia-related expression

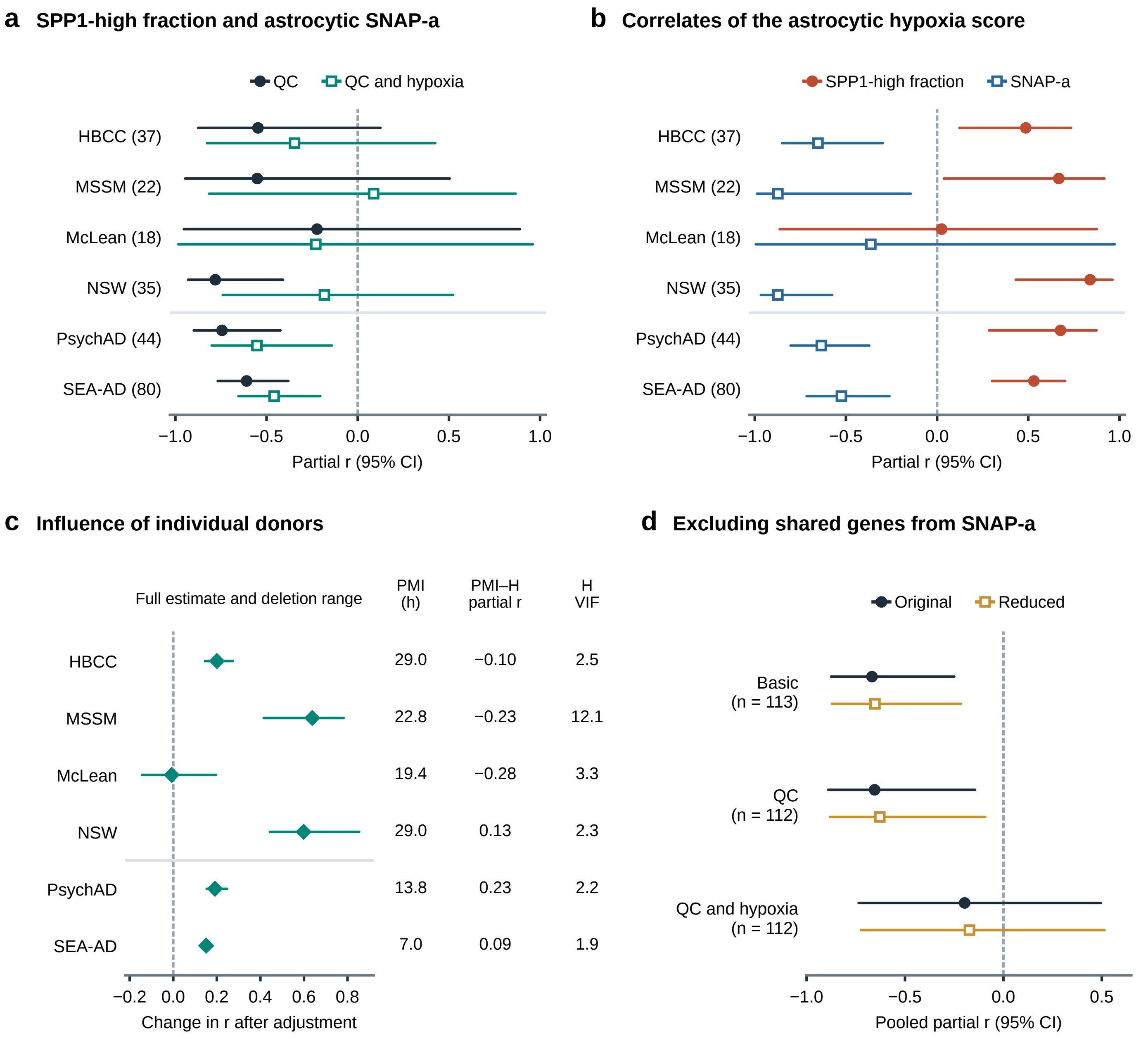



| | PMI (h) | PMI–H partial r | H VIF |
|---|---|---|---|
| HBCC | 29.0 | −0.10 | 2.5 |
| MSSM | 22.8 | −0.23 | 12.1 |
| McLean | 19.4 | −0.28 | 3.3 |
| NSW | 29.0 | 0.13 | 2.3 |
| PsychAD | 13.8 | 0.23 | 2.2 |
| SEA-AD | 7.0 | 0.09 | 1.9 |

**a,** Partial correlations between microglial SPP1-high fraction and projected astrocytic SNAP-a, before and after adding the astrocytic hypoxia score (H) to the quality-adjusted model (QC). Both fits use identical donors in each row. Numbers in parentheses denote donors with schizophrenia in the first five samples and all eligible donors in SEA-AD. The horizontal rule separates the four original banks from the additional samples.

**b,** Partial correlations of each glial measure with H after the same QC adjustment. The pronounced attenuation in MSSM and NSW coincided with strong correlations of opposite sign. In a and b, intervals are pointwise 95% confidence intervals (CIs) based on donor jackknife standard errors and t quantiles on the Fisher scale.

**c,** Change in the correlation in a, calculated as the estimate after adding H minus the QC estimate. Diamonds use all donors. Lines span the estimates obtained by omitting one donor at a time. Columns show median postmortem interval (PMI), its partial correlation with H controlling for the other QC model covariates, and the variance inflation factor (VIF) of H relative to all QC model covariates. PMI measures time since death and cannot resolve terminal physiology.

**d,** Four-bank random-effects estimates in schizophrenia. The reduced projection excludes SPP1, the 700 classifier genes for each bank and all available Hallmark hypoxia genes. Retained weights were rescaled to unit absolute sum. Pointwise 95% CIs use modified Hartung–Knapp inference on the Fisher scale. These exploratory contrasts do not identify the cause of shared expression.

### Supplementary Figure 4. Nuclear sampling precision and refitting the microglial axis after excluding three markers

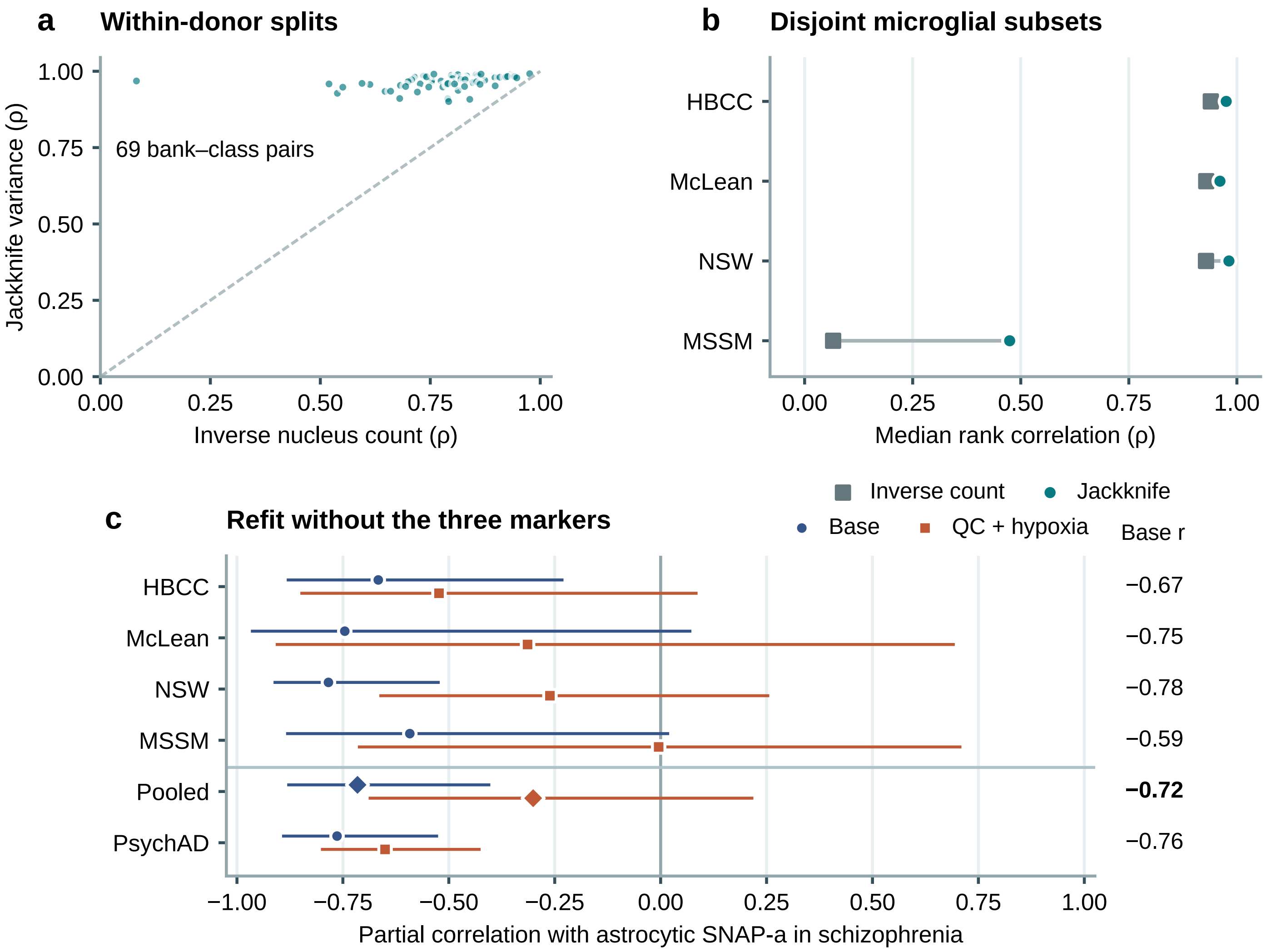



**a,** Each point represents one combination of bank and cell class (69 combinations, 19 classes, 4 966 donor profiles from 335 people). Axes give Spearman correlations across donors with disagreement between two subsets of nuclei, averaged over 40 random splits. The horizontal axis uses inverse nucleus count and the vertical axis uses the trace of the jackknife covariance estimate. Both measures use the same nuclei. The dashed line marks equality.

**b,** Disjoint subsets of microglia. Precision was estimated in one random half of each donor’s nuclei and compared with disagreement measured by repeated splits of the other half. Symbols show median correlations across ten partitions (HBCC, 115 donors, McLean, 38, NSW, 68, MSSM, 50). These diagnostics assess rank agreement conditional on fixed gene weights.

**c,** PTPN2, TYMP and SPP1 were excluded before training. Each row shows a partial correlation between the refitted microglial axis and astrocytic SNAP-a in schizophrenia. Base models include age, sex, postmortem interval, nuclear yield and mean depth for both populations. Orange squares show additional quality and hypoxia adjustment. Circles and squares indicate estimates with pointwise 95% intervals. Diamonds summarize only the four original banks by random-effects meta-analysis. Base sample sizes in row order are 37, 18, 35, 23, 113 and 44. The adjusted pooled estimate uses 112 donors. PsychAD was scored with the fit omitting MSSM. Some PsychAD donors may overlap with MSSM. The sensitivity analysis conditions on the earlier selection of microglia and the three markers.

### Supplementary Figure 5. Glial expression across the lifespan and age-adjusted differences in schizophrenia

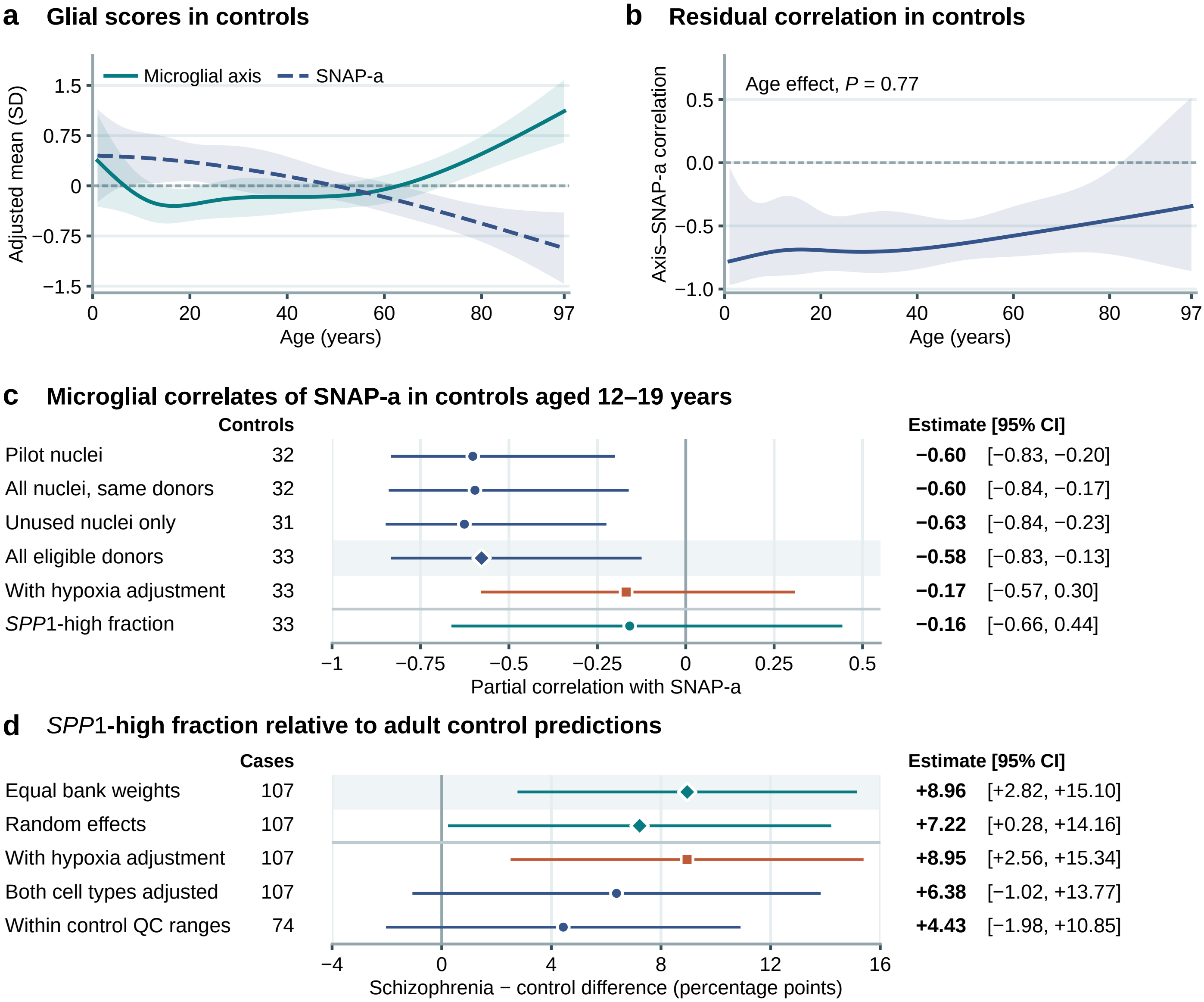


**c** **Microglial correlates of SNAP-a in controls aged 12–19 years**

| | Controls | Estimate | [95% CI] |
| --- | --- | --- | --- |
| Pilot nuclei | 32 | **−0.60** | [−0.83, −0.20] |
| All nuclei, same donors | 32 | **−0.60** | [−0.84, −0.17] |
| Unused nuclei only | 31 | **−0.63** | [−0.84, −0.23] |
| All eligible donors | 33 | **−0.58** | [−0.83, −0.13] |
| With hypoxia adjustment | 33 | **−0.17** | [−0.57, 0.30] |
| *SPP*1-high fraction | 33 | **−0.16** | [−0.66, 0.44] |

**d** *SPP*1**-high fraction relative to adult control predictions**

| | Cases | Estimate | [95% CI] |
| --- | --- | --- | --- |
| Equal bank weights | 107 | **+8.96** | [+2.82, +15.10] |
| Random effects | 107 | **+7.22** | [+0.28, +14.16] |
| With hypoxia adjustment | 107 | **+8.95** | [+2.56, +15.34] |
| Both cell types adjusted | 107 | **+6.38** | [−1.02, +13.77] |
| Within control QC ranges | 74 | **+4.43** | [−1.98, +10.85] |

**a,** Adjusted mean expression scores in 232 controls aged 0.1 to 97 years. The microglial score averages standardized projections learned after excluding SPP1, PTPN2 and TYMP. SNAP-a measures astrocytic synaptic gene expression. Curves adjust for sex, source, nuclear yield and mean depth in each cell type. Fills show pointwise 95% confidence intervals (CIs, HC3).

**b,** Residual correlation between the two scores, allowing their variances to change separately with age. Shading shows pointwise 95% donor-jackknife CIs. P tests variation in correlation with age.

**c,** Partial correlations with SNAP-a in controls aged 12 to 19, adjusting for age, sex and both sampling measures in each cell type. The pilot, complete samples and unused nuclei share donors. The diamond includes all eligible donors. The square adds the astrocytic hypoxia score. The last row substitutes the SPP1-high fraction for the multigene score. Intervals are pointwise 95% donor-jackknife CIs.

**d,** Schizophrenia minus control differences in mean deviations from control predictions for the SPP1-high fraction (148 controls). Diamonds show equal-bank and random-effects estimates. Sensitivities use equal weights. The last row restricts cases to the control ranges for postmortem interval, yield and depth. Intervals are pointwise 95% CIs. The lifespan sample shares 76 adult controls with the four-bank analysis.

### Supplementary Figure 6. Sampling uncertainty matters most when few microglial nuclei are available

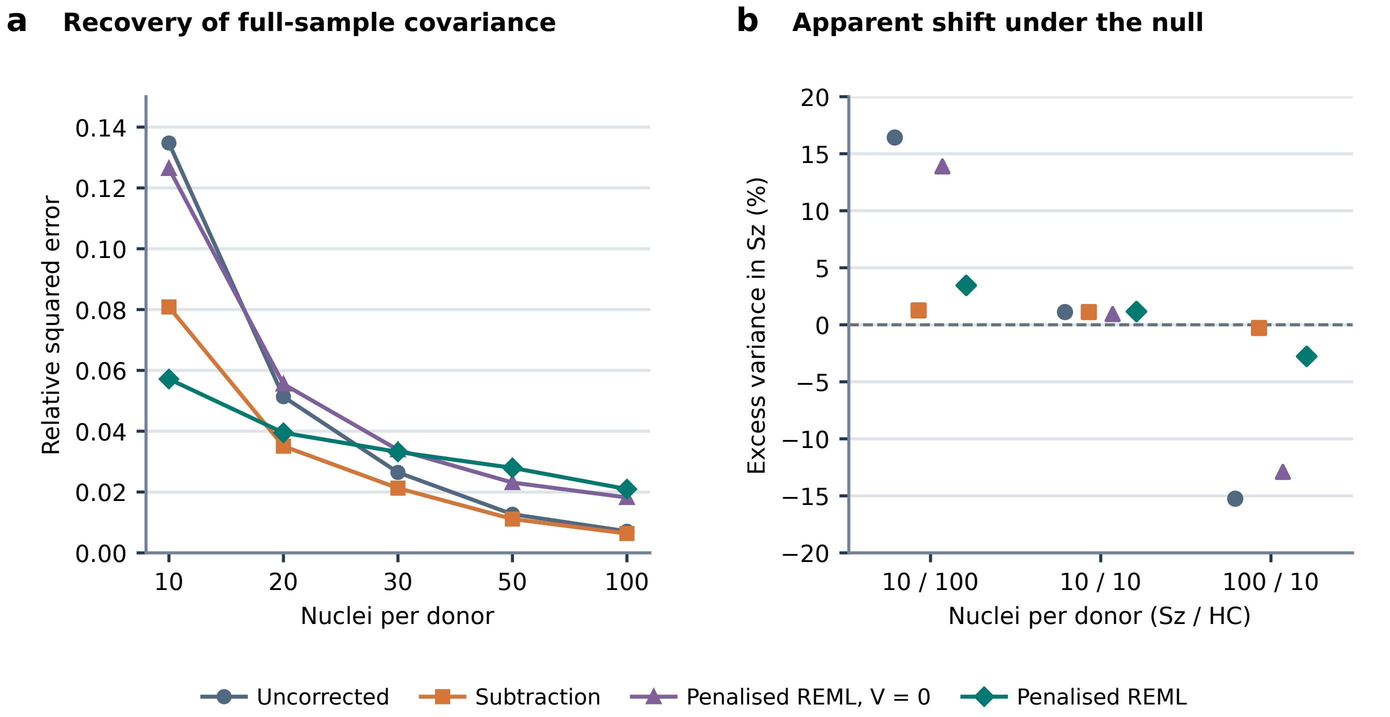


**a,** Recovery of the covariance of the observed full sample as nuclear yield varies. The reference is the uncorrected full-sample estimate. Within donors, precomputed nuclear scores were resampled with replacement 100 times per condition. Relative squared Frobenius error was averaged across banks, folds and repeats.

**b,** Relative excess variance in an artificial schizophrenia group (Sz) compared with controls (HC) drawn from the same donor pool. Labels give the number of nuclei sampled per donor in each group. Points show the average signed trace difference as a percentage of the reference trace over 150 repeats per bank. Both panels compare uncorrected moments, moment subtraction and penalized restricted maximum likelihood (REML) with or without sampling covariance $V$. The experiment measures bias and estimation error. It does not estimate a false-positive rate.

### Supplementary Figure 7. Projection of schizophrenia-associated differences onto a glial covariation axis learned in controls

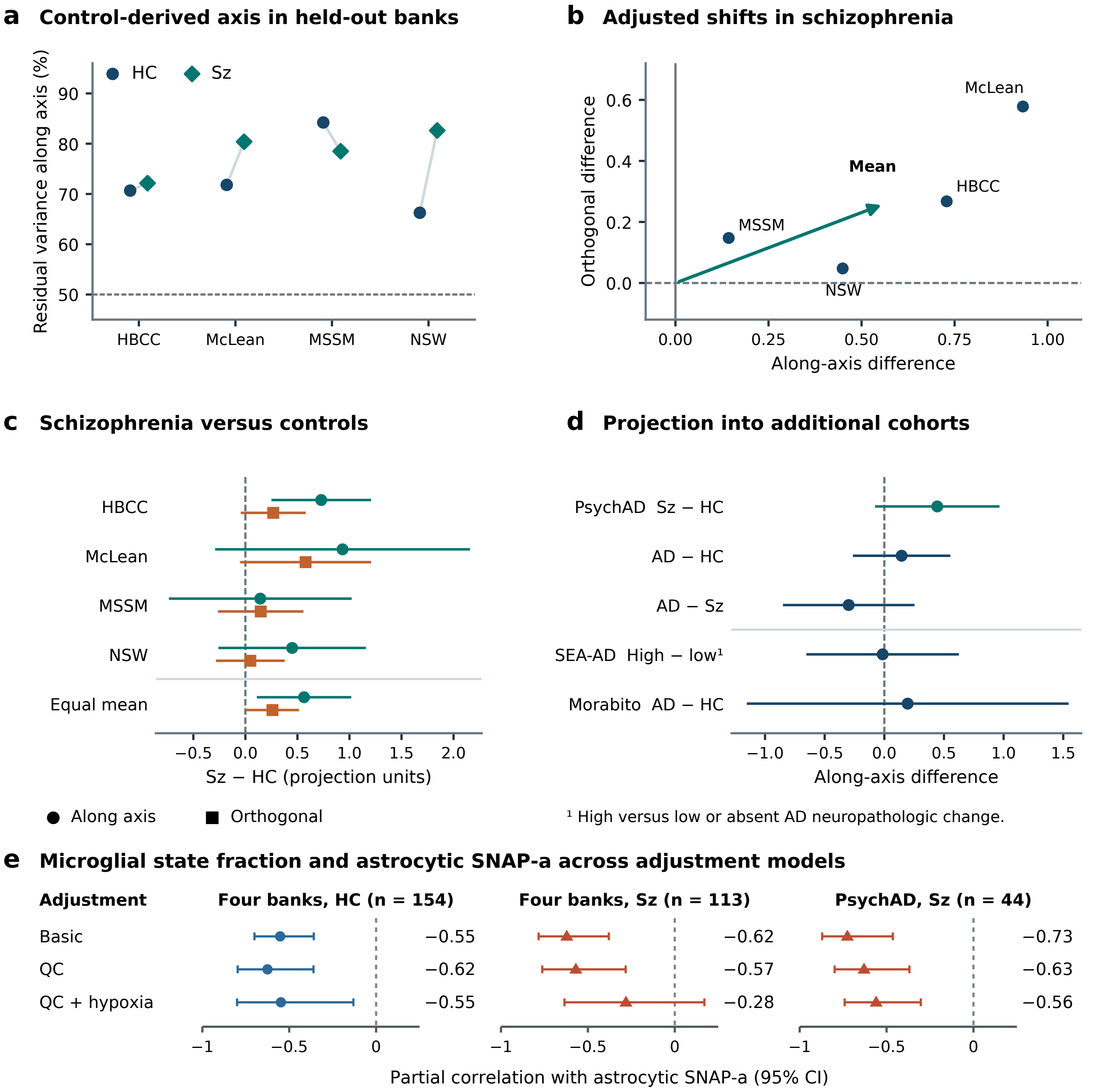



**a,** Proportion of covariate-adjusted variance in two donor readouts captured by the first principal component estimated from controls in the other three brain banks. Inputs were the fraction of microglial nuclei assigned to cluster A without using SPP1 (Fig. 2a) and a sign-reversed astrocytic synaptic programme score (SNAP-a). The dashed line indicates equal variance in the two orthogonal directions.

**b,** Adjusted differences between schizophrenia and control groups in each held-out bank. The arrow shows the equal-bank mean. A positive horizontal coordinate points towards a higher microglial state fraction and lower SNAP-a. A positive vertical coordinate denotes a relative excess of the microglial component.

**c,** Group differences and 95% confidence intervals in the four banks (cases/controls by bank, HBCC 37/76, McLean 18/20, MSSM 23/25 and NSW 35/33). Bank-level intervals condition on the learned direction. The pooled interval incorporates re-estimation of the control covariance and direction under donor deletion, conditional on the existing classifiers.

**d,** Additional comparisons using the fixed direction trained without MSSM. PsychAD included 44 donors with schizophrenia, 99 with Alzheimer's disease and 95 controls. SEA-AD compared high versus low or absent Alzheimer neuropathologic change (39 versus 21). Morabito compared 11 donors with Alzheimer's disease and 6 controls with complete covariates. Values are differences in projection units after scaling each input by its training-control standard deviation.

**e,** Partial correlations between the cluster A fraction and SNAP-a under basic adjustment, additional quality and sampling adjustment (QC), and further adjustment for astrocytic hypoxia. The four banks receive equal weight. PsychAD uses the fixed classifier trained without MSSM. Pointwise 95% confidence intervals are shown. The QC estimates also appear in Fig. 4a. The analyses are exploratory.

### Supplementary Figure 8. Microglial cluster A fractions in PsychAD

| Sample | Sz (n) | HC (n) | Adjusted difference (Sz − HC) | Estimate (95% CI) |
|---|---|---|---|---|
| **Concordant** | 48 | 97 | | **8.89** (−4.55, 22.03) |
| **Expanded** | 53 | 97 | | **11.78** (−1.23, 24.70) |

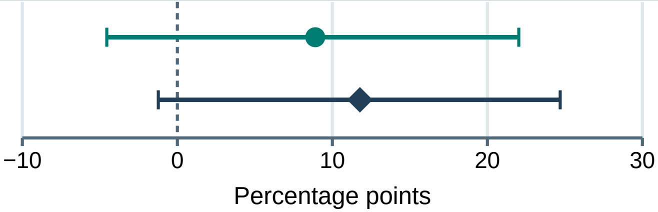


Points show the adjusted difference in the percentage of microglial nuclei assigned to cluster A between donors with schizophrenia (Sz) and controls (HC). The 700-gene classifier excluded *SPP1*. Normalization and cluster centroids were fixed using controls from HBCC, McLean and NSW before application to PsychAD.

The concordant sample required agreement between diagnostic annotations. The expanded sample added five donors with schizophrenia and retained the same 97 controls. Both samples excluded potential matches identified by screening. Models adjusted for age, age squared, an age-capping indicator, sex, postmortem interval, nuclear yield, sequencing depth, gene detection and variation in depth. Horizontal lines show 95% percentile confidence intervals from 3 000 donor bootstrap samples stratified by diagnosis. Both estimates were positive and both intervals included zero. Source data are in Supplementary Data 3, sheet D3.5.

### Supplementary Figure 9. Sensitivity of microglial associations with SNAP-a

#### a Schizophrenia–control differences in the correlation between SPP1-high fraction and SNAP-a

| Sample | Model | n | Estimate (95% CI) |
|---|---|---|---|
| **Original four banks** | Base | 267 | **−0.33** (−1.07, 0.41) |
| | Base + QC | 266 | **0.01** (−0.85, 0.88) |
| | Base + QC + H | 266 | **0.21** (−0.74, 1.17) |
| **PsychAD replaces MSSM** | Base | 358 | **−0.47** (−1.02, 0.08) |
| | Base + QC | 358 | **−0.28** (−0.93, 0.37) |
| | Base + QC + H | 358 | **−0.03** (−0.71, 0.65) |

**Fisher z difference (Sz − HC)**

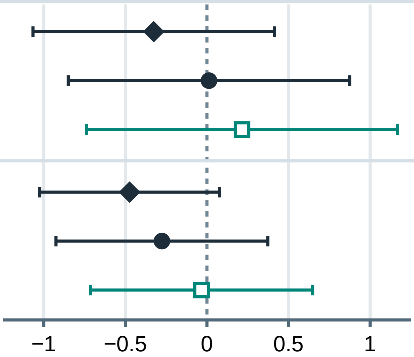


#### b SNAP-a correlations in schizophrenia after adjustment for the other two markers

| | High fractions by bank | | | | Four banks, high fractions | PsychAD, log expression |
|---|---|---|---|---|---|---|
| **Marker** | HBCC | McLean | MSSM | NSW | n = 113 r (95% CI) | n = 44 r (95% CI) |
| *PTPN2* | 0.10 | 0.42 | 0.23 | −0.15 | 0.079 (−0.552, 0.653) | 0.213 (−0.163, 0.535) |
| *TYMP* | −0.18 | −0.30 | 0.40 | −0.08 | −0.103 (−0.534, 0.370) | −0.398 (−0.647, −0.072) |
| *SPP1* | −0.56 | −0.62 | −0.71 | −0.37 | −0.533 (−0.830, −0.002) | −0.524 (−0.742, −0.205) |

Bank-specific partial r −0.8 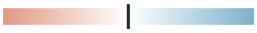 +0.8

PsychAD expression uses $\log_2$(1 + counts per million).

#### c Hypoxia score variation explained by quality and sampling covariates

| | | Hypoxia score | | SPP1-high and SNAP-a | | QC-adjusted r with hypoxia | |
|---|---|---|---|---|---|---|---|
| **Sample** | **n** | **$R^2$** | **VIF** | **QC** | **QC + H** | **SPP1-high** | **SNAP-a** |
| HBCC | 37 | 60.4% | 2.53 | −0.55 | −0.35 | +0.49 | −0.65 |
| McLean | 18 | 69.5% | 3.28 | −0.22 | −0.23 | +0.02 | −0.36 |
| MSSM | 22 | 91.7% | **12.06** | −0.55 | +0.09 | +0.67 | −0.87 |
| NSW | 35 | 55.8% | 2.26 | −0.78 | −0.18 | +0.84 | −0.87 |
| PsychAD | 44 | 54.4% | 2.19 | −0.74 | −0.55 | +0.68 | −0.64 |
| SEA-AD | 80 | 47.5% | 1.90 | −0.61 | −0.46 | +0.53 | −0.52 |

**a,** Points compare the partial correlation between the microglial *SPP1*-high fraction and the astrocytic synaptic gene expression score (SNAP-a) in schizophrenia (Sz) and controls (HC). Each estimate subtracts the Fisher-transformed correlation in HC from that in Sz. The second analysis replaces the Mount Sinai brain bank (MSSM) with PsychAD. Base models include age, sex, postmortem interval and sampling measures for both cell types. QC adds quality covariates and H adds the astrocytic hypoxia score. All six 95% confidence intervals include zero.

**b,** Each row shows the partial correlation of one microglial marker with SNAP-a in Sz after adjustment for the other two markers. The four banks use the fraction of nuclei with high expression of each gene. PsychAD uses continuous log-transformed expression. Colours indicate bank-specific correlations. Pooled intervals in a and b use donor jackknife errors and modified Hartung–Knapp adjustment. Intervals in b are pointwise.

**c,** $R^2$ gives the fraction of variation in H explained by QC model covariates. VIF is the variance inflation factor for H. The QC and QC + H columns compare the same donors. The final two columns give the partial correlations of each glial measure with H after QC adjustment. The four banks and PsychAD include donors with Sz. SEA-AD includes all eligible donors.

### Supplementary Figure 10. Sensitivity of the cluster A and B analyses in Fig. 6

#### a Cluster A contribution to the Remaining SPP1-high fraction in schizophrenia versus controls (Fig. 6g)

| Sample | Analysis | Sz / HC (n) | Sz − HC | Difference (95% CI) | Holm P |
|---|---|---|---|---|---|
| **Four banks** | **Equal weights, bootstrap** | **114 / 155** | | **+6.76 (2.88, 10.64)** | **0.0038** |
| | Equal weights, jackknife | 114 / 155 | | +6.76 (1.99, 11.53) | 0.0236 |
| | Random effects | 114 / 155 | | +5.47 (−1.50, 12.45) | 0.351 |
| | Exclude PVM-like nuclei | 107 / 149 | | +7.00 (2.17, 11.83) | 0.0198 |
| **PsychAD** | Subtype probabilities | 48 / 97 | | +3.83 (−2.78, 10.43) | 1.000 |
| | Atlas labels | 48 / 97 | | +3.86 (−2.81, 10.52) | 1.000 |

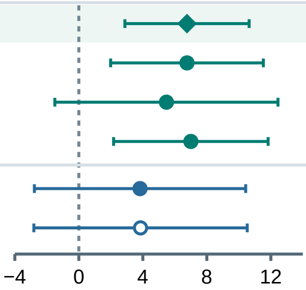


#### b How much of the Remaining signal comes from cluster A?

| Sample | Cluster A share | HC | Sz | Sz − HC (points) | Difference (95% CI) |
|---|---|---|---|---|---|
| **Four banks** | SPP1-high weighted | 54.5% | 74.8% | | +20.37 (6.44, 34.31) |
| | All Remaining | 24.2% | 38.9% | | +14.68 (4.68, 24.67) |
| | **Difference** | 30.2 pt | 35.9 pt | | **+5.69 (−4.71, 16.10)** |
| **PsychAD** | SPP1-high weighted | 82.0% | 88.6% | | +6.57 (−2.60, 15.73) |
| | All Remaining | 44.2% | 51.4% | | +7.18 (−6.94, 21.30) |
| | **Difference** | 37.8 pt | 37.2 pt | | **−0.61 (−10.35, 9.13)** |

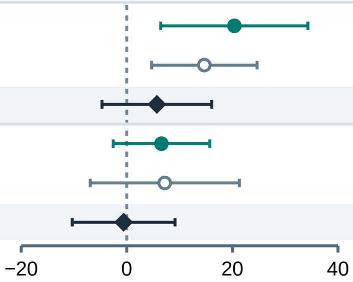


#### c Correlations with astrocytic SNAP-a after quality and hypoxia adjustment (Fig. 6h)

| Sample | n | Base model | | | Base + QC | | | Base + QC + hypoxia | | |
|---|---|---|---|---|---|---|---|---|---|---|
| | | ● r (A) | ○ r (B) | BH q | ● r (A) | ○ r (B) | BH q | ● r (A) | ○ r (B) | BH q |
| **Four banks, Sz** | 113* | −0.68 | +0.15 | 0.0301 | −0.67 | +0.20 | 0.0473 | −0.28 | +0.19 | 0.173 |
| **PsychAD, Sz** | 44 | −0.77 | +0.34 | 0.0008 | −0.74 | +0.20 | 0.0015 | −0.54 | +0.06 | 0.0616 |
| Four banks, HC | 154 | −0.55 | +0.07 | 0.0533 | −0.66 | +0.02 | 0.0592 | −0.55 | +0.18 | 0.0592 |
| PsychAD, HC | 95 | −0.49 | +0.26 | 0.0001 | −0.49 | +0.26 | 0.0001 | −0.44 | +0.27 | 0.0015 |
| PsychAD, AD | 99 | −0.48 | +0.24 | 0.0001 | −0.46 | +0.24 | 0.0001 | −0.24 | +0.26 | 0.0048 |
| SEA-AD, all | 80 | −0.59 | +0.19 | 0.0015 | −0.63 | +0.25 | 0.0015 | −0.50 | +0.22 | 0.0035 |

#### d Contributions and within-cluster SPP1-high rates in schizophrenia (Fig. 6h)

| Sample | Measure | n | ● Cluster A ○ Cluster B | r (A) | r (B) | Paired P | BH q |
|---|---|---|---|---|---|---|---|
| **Four banks** | Contribution | 106 | | −0.68 | +0.07 | 0.0333 | 0.0515 |
| | **Within-cluster rate** | 106 | | −0.61 | −0.55 | 0.753 | 0.943 |
| | Rate, ≥5 per cluster | 92 | | −0.61 | −0.54 | 0.447 | 0.831 |
| | Contribution, adjust for A | 113 | | −0.43 | +0.02 | 0.0964 | 0.434 |
| **PsychAD** | Contribution | 36 | | −0.68 | +0.11 | 0.0247 | 0.0450 |
| | **Within-cluster rate** | 36 | | −0.51 | −0.34 | 0.494 | 0.943 |
| | Rate, ≥5 per cluster | 24 | | −0.72 | −0.58 | 0.696 | 0.883 |
| | Contribution, adjust for A | 44 | | −0.50 | +0.09 | 0.0628 | 0.434 |

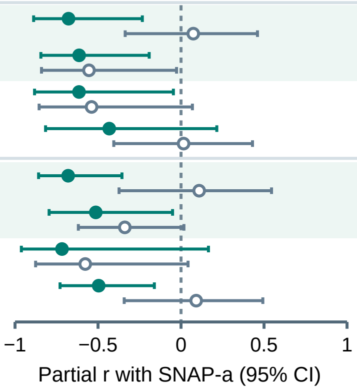


**a,** The Remaining weight equals one minus the probability of membership in the *GPNMB*-associated subtype. For each donor, the cluster A contribution is the sum of Remaining-weighted *SPP1*-high probabilities in A divided by the number of eligible microglial nuclei across both clusters. Adjusted schizophrenia (Sz) minus control (HC) differences use a wild bootstrap in row 1 and donor jackknife errors elsewhere. Holm correction covers four components per analysis. The PVM filter excludes nuclei expressing at least two of eight perivascular macrophage markers. PsychAD uses the concordant sample in Supplementary Fig. 8 and either predicted probabilities or atlas labels.

**b,** The first two rows per sample give cluster A’s share of the Remaining *SPP1*-high signal and of total Remaining weight, respectively. Row 3 subtracts the second share from the first in percentage points (pt). Banks receive equal weight. Contrasts use unrounded values.

**c,** Partial correlations relate A and B contributions to astrocytic SNAP-a. Models add quality covariates (QC) and then astrocytic hypoxia scores. * Four-bank Sz includes 113 donors at baseline and 112 after QC. Paired tests on the Fisher z scale use Benjamini–Hochberg (BH) adjustment across 18 tests. AD, Alzheimer’s disease.

**d,** Rows 1 and 2 use the same donors with Sz. Within-cluster rates divide the weighted *SPP1*-high sum by the total Remaining weight in that cluster. Row 3 requires ≥5 weighted nuclei per cluster. Row 4 adjusts for the A fraction in the full sample. BH adjustment covers 17, 17, 13 and 18 paired tests by row, respectively. Four-bank correlations use random effects. Pointwise 95% confidence intervals assume fixed classifier weights. All analyses are exploratory.
